# Distinct ERα-Dependent Hepatic Responses to Diethylstilbestrol and 17β-Estradiol in Male and Female Rats

**DOI:** 10.64898/2026.11.30.770259

**Authors:** Kaitlyn K. Venneman, Manasi Kotulkar, Diego Paine-Cabrera, Constance A. Mitchell, Udayan Apte

## Abstract

Disruption of estrogen receptor alpha (ERα) signaling in the liver by endocrine disrupting chemicals (EDCs) is linked to obesity, metabolic dysfunction, and hepatocellular carcinoma (HCC), yet the underlying mechanisms remain unclear. To elucidate these mechanisms, we treated male and female WT and ERα knockout (KO) rats with either 17β-estradiol (17β, an endogenous estrogen) or diethylstilbestrol (DES, a known EDC). We then assessed liver-to-body weight ratio, proliferation, and hepatic transcriptomic changes. In addition, we used Ingenuity Pathway Analysis (IPA) and Gene Set Enrichment Analysis (GSEA) to identify impacted upstream regulators and enriched pathways. Both 17β and DES increased hepatic proliferation in WT rats, but only DES induced hepatomegaly. These changes were absent in ERα KO rats. RNA-seq revealed differentially expressed genes that are preferentially regulated by 17β or DES in WT rats. In WT males, DES promoted a pro-oncogenic environment characterized by enhanced proliferative signaling and suppression of immune surveillance mechanisms. 17β induced tumor-suppressive mechanisms such as activation of DNA repair signaling. Female WT DES- and 17β-treated rats showed a similar response with some key differences. For instance, both males and females showed enrichment of MYC target genes, however only males showed a predicted inhibition of HNF4α. MYC, a well-characterized proto-oncogene, is negatively regulated by HNF4α. Finally, WT DES-treated rats showed a dose response in hepatomegaly, proliferation, and transcriptomic changes.

These findings indicate that DES consistently promotes oncogenic signaling that leads to hepatomegaly, a precursor of hepatic carcinogenesis, in a dose-responsive manner. Natural estrogen, however, activates tumor-suppressive pathways that prevent hepatomegaly.

## Introduction

As the central metabolic organ of the body, the liver is the most common target of chemical carcinogenesis. Nuclear receptor activation, including activation of Estrogen Receptor Alpha (ERα), is a collection of molecular initiating events that drive hepatocarcinogenesis. Rodent studies have shown that, although the liver expresses both ERα and Estrogen Receptor Beta (ERβ), ERα is predominantly expressed in the hepatocytes whereas ERβ is primarily expressed in activated hepatic stellate cells (Eisenfeld and Aten 1987; Zhang et al. 2018; Zhou et al. 2001). Consequently, ERα serves as the principal mediator of estrogenic signaling in both male and female livers (Khristi et al. 2019; Lee, Kim, and Jung 2019). This receptor-driven signaling occurs alongside extensive metabolic processing of estrogens by members of the cytochrome P450 (CYP) enzyme superfamily. Multiple CYPs, including CYP1A2, CYP1B1, and CYP3A4, catalyze hydroxylation of estrone, estradiol, and a major estradiol metabolite, 2-hydroxyestradiol, contributing to a large proportion of estrogenic metabolism in the liver (Fuentes and Silveyra 2019; Gilani 2023; Gilani and Cassagnol 2025; Lee et al. 2003; Tsuchiya, Nakajima, and Yokoi 2005). In addition, estradiol also enhances expression of several CYPs, including CYP2A6, CYP3A4, and CYP2B6 (Choi, Koh, and Jeong 2013). Taken together, this research demonstrates that ERα plays a central role in hepatic physiology both directly and as part of a broader transcription factor signaling network (Wang et al. 2019).

In 1996, the United States EPA broadly defined an endocrine disruptor as “an exogenous agent that interferes with the production, release, transport, metabolism, binding, action, or elimination of natural hormones in the body responsible for the maintenance of homeostasis and the regulation of developmental processes” (Kavlock et al. 1996). Early research on endocrine-disrupting chemicals (EDCs) primarily emphasized effects on the reproductive system. However, additional research has shown that the effects of EDCs are not limited to classical endocrine pathways but also include disruption of whole-body energy homeostasis (Le Magueresse-Battistoni 2021; Zoeller et al. 2012; Mahboobifard et al. 2022). Hepatic ERα activity influences synthesis and secretion of signaling molecules necessary for coordinated metabolic communication across the liver, fat, muscles, and brain. This, in addition to the vital role of the liver in mediating energy homeostasis and xenobiotic detoxification, makes ERα a critical target of EDCs (Heindel et al. 2017).

Disruption of ERα-mediated signaling in the liver is associated with a range of metabolic disorders, including Metabolic Dysfunction-Associated Steatotic Liver Disease (MASLD), and substantial evidence indicates that such conditions can progress to hepatocellular carcinoma (HCC). In MASLD, excess free fatty acids and toxic lipid species drive ER stress, mitochondrial dysfunction, and generation of reactive oxygen species, all molecular insults that promote DNA damage, genomic instability, and mutational stress that help initiate carcinogenesis (Cano et al. 2021; Rada et al. 2020). In parallel, EDCs have also been linked to these same metabolic disease endpoints, further emphasizing their link to HCC development through the disruption of ERα-dependent pathways (Ahn and Jeung ; Cano et al. 2021; Foulds et al. 2017; Mosca et al. 2024). Because many EDCs mimic and disrupt hormonal signaling, they can distort the tightly regulated estrogenic signaling required for maintaining hepatic metabolic homeostasis, thereby promoting disease progression.

Although ERα is present in both sexes, reported expression levels and disease susceptibility are context dependent. In both humans and rodents, estrogen signaling has been associated with protection against liver cancer in females, particularly prior to menopause, and increased susceptibility in males (Della Torre, Cherubini, and Valenti 2024; Le Magueresse-Battistoni 2021; Meda et al. 2020; Hassan et al. 2017). Additional evidence also highlights broader sex-dependent patterns in liver xenobiotic expression and cancer risk. For example, studies in rodent liver models have identified over 1000 genes with sex-dependent expression that have substantial effects on liver metabolic function and pathophysiology. In humans, sex differences in drug metabolism are partially attributable to female-predominant expression of CYP3A4, an important cytochrome P450 enzyme involved xenobiotic metabolism (O’Brien et al. 2021; Waxman and Holloway 2009).

Although ERα disruption and EDC exposure can each contribute to metabolic dysfunction and HCC, their combined effects on the liver remain poorly understood. This gap in knowledge is due in part to the complexity of sex-dependent ERα signaling. In this study, we sought to further define these mechanisms by examining ERα-dependent pathways after treatment with either endogenous estrogen or diethylstilbestrol, a known EDC.

## Materials and Methods

### Animals

All animals were housed in facilities accredited by the Association for Assessment and Accreditation of Laboratory Animal Care at the University of Kansas Medical Center (KUMC) under a standard 12hr light/dark cycle with free access to chow and water. All studies were approved by the Institutional Animal Care and Use Committee at KUMC. This study used Sprague-Dawley male and female wild type (WT) and estrogen receptor alpha (*Esr1)*-knockout (KO) rats. The generation, genotyping, and characterization of the KO rats have been described previously in detail (Rumi et al. 2014). The breeding pairs used to generate rats for this study were provided by the lab of Dr. Michael Soares at the University of Kansas Medical Center. An n = 5 was used for all groups, and all rats were aged 12-16 weeks at the time of treatment.

### Chemical Exposure and Sample Collection

The experimental protocol and data analysis workflow for this study is depicted in **Figure 1a-**c. The study design is based on previously published study by Gwinn et al. and consistent with other similar studies (Gwinn et al. 2020; Ledbetter et al. 2024; US EPA 2026). All WT rats received a 10 mg/kg dose of either 17β-estradiol (17β, Sigma Aldrich cat #3301, CASRN: 50-28-2) or diethylstilbestrol (DES, Sigma Aldrich cat #D4628, CASRN: 56-53-1). Compound selection and high dose were based on previous rat *in vivo* studies and were focused on identifying a dose expected to induce tumorigenesis in a two-year bioassay (Williams et al. 1993). In addition, separate groups of WT rats received either 0.1 mg/kg or 1 mg/kg dose of DES to establish a dose response. All control WT and KO rats received an equivalent volume of vehicle, carboxymethylcellulose sodium (CMC NA, Sigma-Aldrich cat# C5678, CASRN: 9004-32-4). Rats were treated via oral gavage once daily for five days and euthanized on the sixth day approximately 24hrs after the final dose was given. At the time of necropsy, blood was collected and allowed to clot at room temperature for 10min and then centrifuged at 7000 rcf for 15 min at 4° C to isolate serum. Livers were removed and weighed to calculate liver-to-bodyweight (LW:BW) ratios. A portion of the liver was fixed in 4% formaldehyde for 48hrs, followed by an additional 24hrs in ethanol. These were then processed to obtain paraffin-embedded tissue sections for histology. A second portion of the liver was cryopreserved in O.C.T compound (Fisher Scientific cat# 23-730-571). All remaining liver tissue was flash-frozen in liquid nitrogen and stored at -80 °C for future analysis.

**Figure 1:**
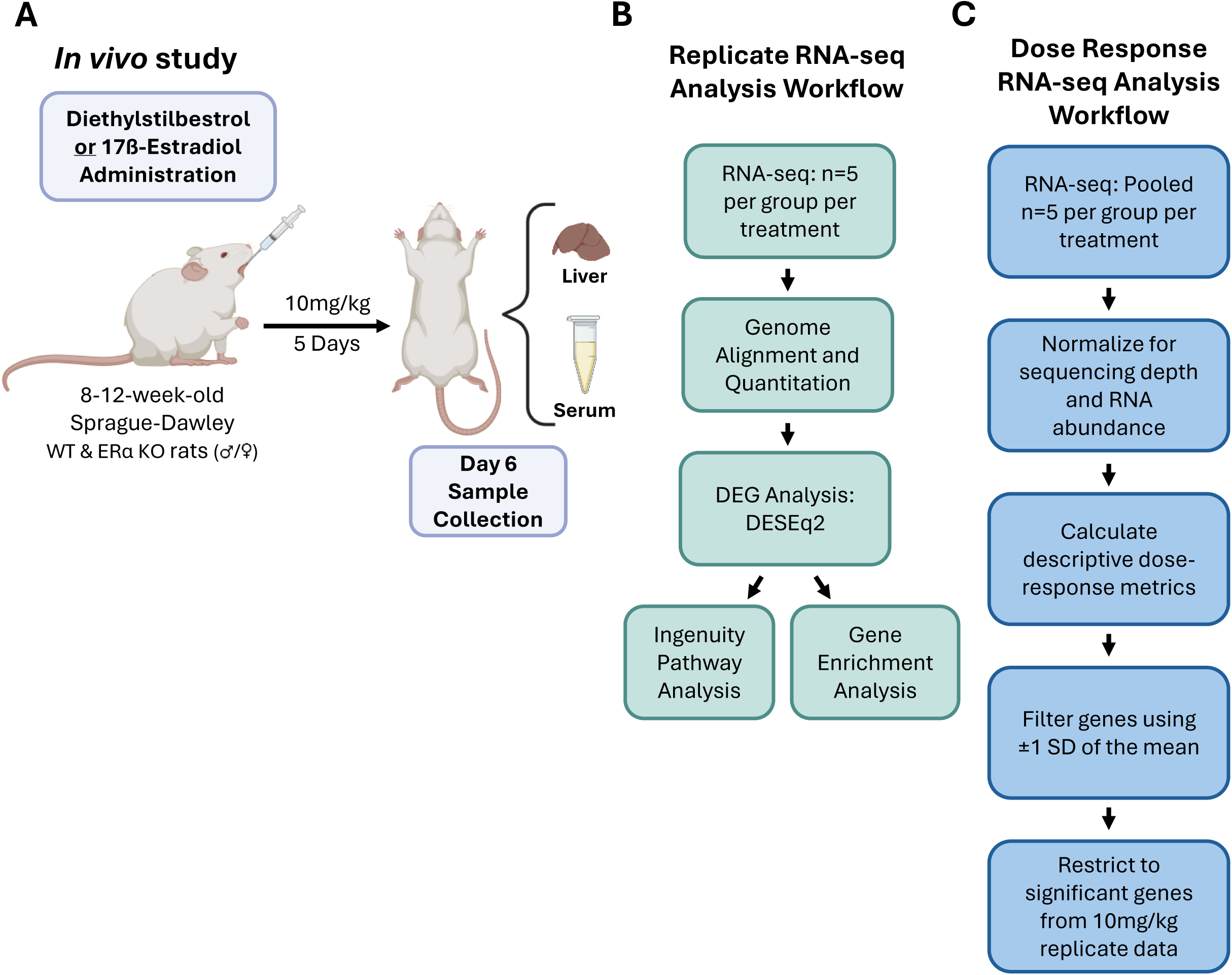
(A) Overall study design and bioinformatic data analysis workflow for (B) replicate data, and (C) pooled dose response data.

### Immunohistochemical Staining

Paraffin-embedded liver sections (5 μm thick) were used for Ki67 immunohistochemical staining (Cell Signaling Technology cat #12202S, dilution 1:400) as previously described (Wolfe et al. 2011).

### RNA-Sequencing

Sequencing and alignment for the male and female WT and KO control and 10 mg/kg treated samples were performed as previously described (Venneman et al. 2026). These samples constitute the replicate 10 mg/kg dataset and will be referred to as the replicate dataset throughout the remainder of this paper. For the dose response portion of the study, total RNA was isolated from frozen liver tissues of male and female WT rats treated with 0.1, 1, or 10 mg/kg of DES using the Invitrogen™ TRIzol™ Reagent (Thermo Fisher cat #15596018) according to the manufacturer’s protocol. Equal amounts of RNA from each biological replicate (n = 5 per group) were pooled by treatment group prior to library preparation. Quality of isolated RNA was assessed using the Agilent TapeStation 4200, and all samples had RNA integrity number equivalent (RIN^e^) values greater than 9.0. cDNA libraries were generated using the Tecan Universal Plus mRNA-seq kit. Libraries were sequenced on an Illumina NovaSeq X Plus system to a depth of approximately 25 million paired-end reads (100 bp read length). Services were provided by the University of Kansas Medical Center Genome Sequencing Facility. Raw FASTQ files were then aligned to the rat genome (GRCr8), and genes were counted using the STAR software (Version 2.7.11) run on an HPE DL380 Gen 10 8SFF CTO high-performance server.

### Bioinformatic Analysis

In the replicate datasets, DEG analysis was performed with DESeq2 (Version 1.42.1) in R Studio (Version 4.3.3, RStudio Team) using the pair-fed group as the control. WT treated rats were then compared to their corresponding KO treated rats to identify DEGs unique to WT treatment (p-value < 0.05, |log_2_FC| > 1). Statistically significant DEGs were obtained exclusively from the replicate 10 mg/kg datasets. Gene Set Enrichment Analysis (GSEA) was performed using the fgsea (Version 1.28.0) R package with the Hallmark gene sets for *Rattus norvegicus* from MSigDB (Liberzon et al. 2015) to identify common and unique pathways between treatments. In GSEA, genes were ranked according to the Wald statistic from DESeq2, which measures the strength of differential expression. Enrichment scores were calculated with the multilevel adaptive procedure to estimate significance, and ties in the ranking were handled arbitrarily by fgsea. Pathways with padj < 0.05 were considered significant. Uncharacterized loci (LOC-designated transcripts) were identified and excluded from GSEA analyses due to limited functional annotation. For exploratory analysis of the pooled 0.1 mg/kg, 1 mg/kg, and 10 mg/kg datasets, counts were normalized using the median of ratio method with DESeq2 in R Studio. Log_2_FC relative to control was calculated to assess directional transcriptional changes. Complete differential expression results, including LOCs, are provided in **Files S1a** and **S1b**. QuPath (Version 0.7.0) was used to calculate cell-level measurements from Ki67-stained slides (n = 5, 3 images per rat) and included mean cell count, mean cell area, and mean nucleus area (**Tables 1** and **5**).

**Table 1:** Cell size measurements (µm^2^) in male Ki67 IHC staining.

|  | **WT Ctrl** | **WT 17β** | **WT DES** | **KO Ctrl** | **KO 17β** | **KO DES** |
|---|---|---|---|---|---|---|
| Mean Cell Count | 637 | 696<br>(9.3% ↑) | 577<br>(9.4% ↓) | 625 | 725<br>(16.0% ↑) | 720<br>(15.2% ↑) |
| Mean Cell Area | 275.6 | 258.0<br>(6.4% ↓) | 295.0<br>(7.0% ↑) | 281.1 | 252.1<br>(10.3% ↓) | 253.8<br>(9.7% ↓) |
| Mean Nucleus Area | 36.0 | 38.7 | 36.3 | 36.5 | 40.1 | 39.6 |

### Graphs and Statistical Analysis

Dot plots, PCA plots, distribution plots, and heat maps were produced in RStudio (Version 4.3.3, RStudio Team) using the R packages ggplot2 (Version 3.5.1) and pheatmap (Version 1.0.13). Bar and line graphs with their corresponding statistical analyses were produced in GraphPad Prism 8. Since more than three groups were compared, an ANOVA was used followed by a Tukey multiple comparison post-hoc test. Statistical significance was considered at p < 0.05. Ki67 immunohistochemistry quantification was performed with QuPath (Version 0.7.0).

## Results

### Hepatomegaly is present in WT male rats treated with diethylstilbestrol

WT and ERα KO rats were treated with either 17β-estradiol (17β) or diethylstilbestrol (DES). There were no significant changes in LW:BW ratio in either WT or KO rats treated with 17β compared to control. KO rats treated with DES also did not display any significant changes. However, WT rats treated with DES showed a significant increase in LW:BW ratio compared to both control and 17β-treated rats (**Fig. 2a**). In addition, WT rats treated with 17β or DES showed a significant increase in hepatocyte proliferation compared to control, as evidenced by Ki67 immunohistochemistry (IHC) staining (**Fig. 2b-c**). The increase in proliferation was not significantly different between WT and KO 17β-treated rats. However, proliferation was significantly higher in WT-DES treated rats compared to WT 17β-treated rats. This increase in proliferation was not seen in vehicle-treated control rats or in KO treated rats, regardless of compound (**Fig. 2b**). Though proliferation was seen after both treatments, LW:BW ratio only increased in DES-treated rats.

**Figure 2:**
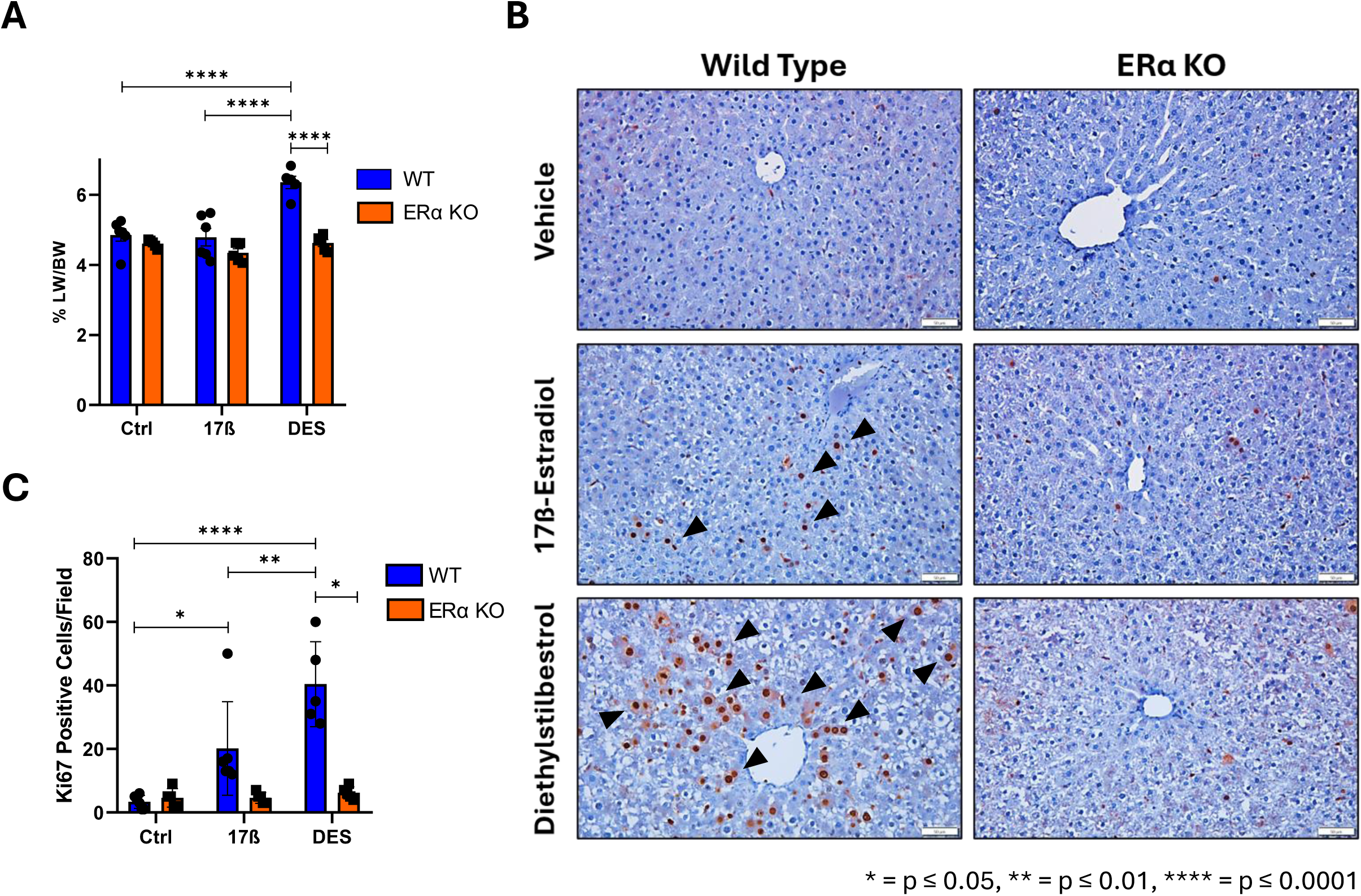
Effects of 17β and DES treatment on male WT and KO rats. (A) Liver-to-bodyweight (LW:BW) ratio in male WT and KO rats treated with control, 17β-estradiol (17β), or diethylstilbestrol (DES). (B) Quantification of Ki67 in male WT and KO rats treated with control, 17β, or DES. (C) Ki67 immunohistochemistry staining (IHC) of male WT and KO rats treated with control, 17β, or DES. *= p<0.05, **=p<0.01, ****=p<0.0001. Scale: 50µm.

### No difference in cell size in male rats treated with either 17β or DES

One potential mechanism behind the hepatomegaly observed in the male rats following DES treatment is cellular hypertrophy. We determined cell and nucleus size using the QuPath software as described in the methods section. A distribution plot of both cell area and nucleus area indicate similar distributions for all treatment groups (**Fig. 3a** and **3c**). Mean cell and nucleus area showed no significant differences between treatment groups (**Fig. 3b** and **3d**; **Table 1**). Together, these data indicate that there is no cellular hypertrophy in male treated rats.

**Figure 3:**
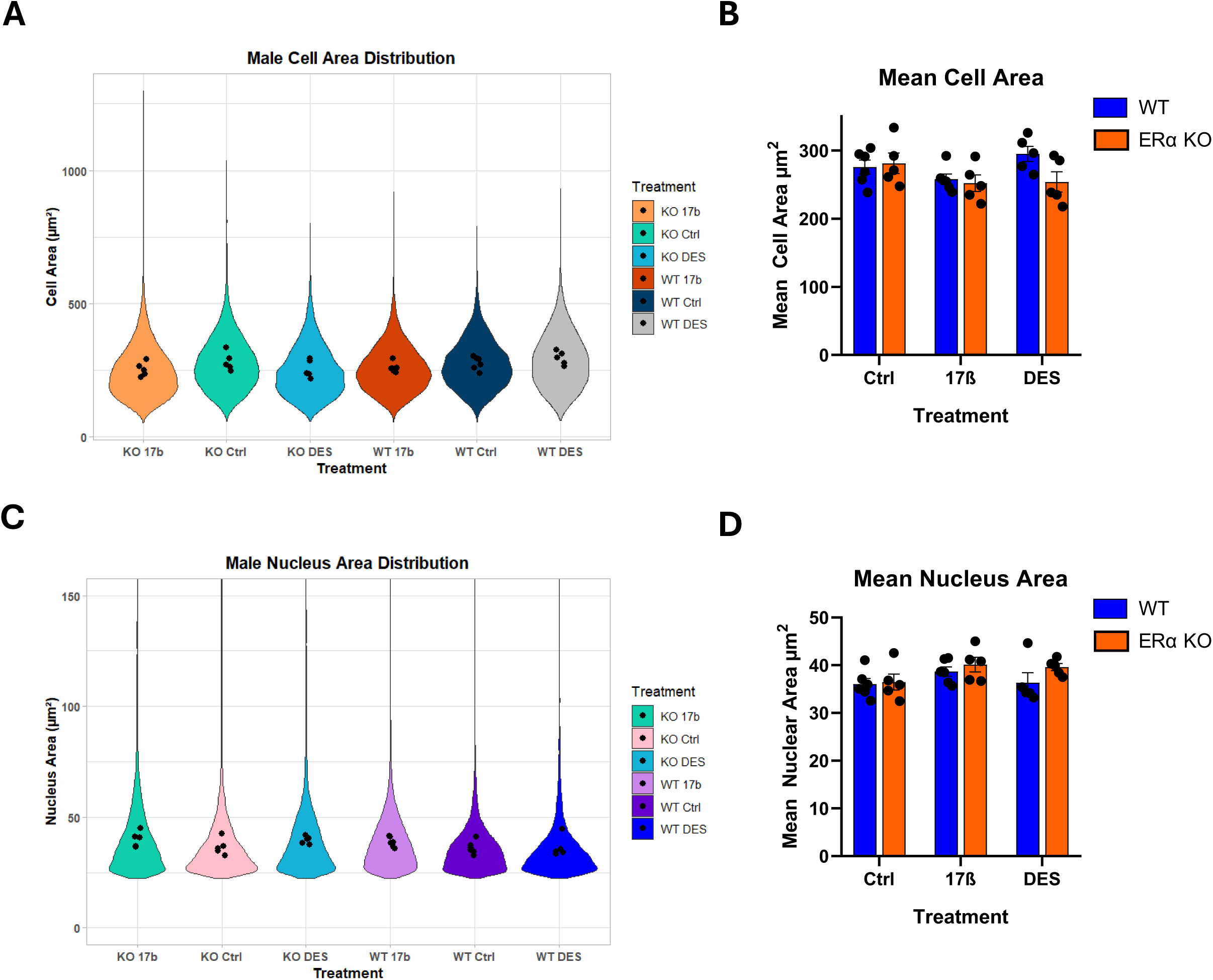
Effects of 17β and DES treatment on cell-level measurements in male WT and KO rats. (A) Distribution of cell area in male WT and KO rats treated with control, 17β, or DES. (B) Mean cell area in male WT and KO rats treated with control, 17β, or DES. (C) Distribution of nucleus area in male WT and KO rats treated with control, 17β or DES. (D) Mean nucleus area of male WT and KO treated with control, 17β or DES.

### Transcriptomic changes in male rats treated with either 17β or DES

Principal component analysis (PCA) revealed that transcriptomic variation was strongly associated with genotype (**Fig. 4a**). In a linear model, genotype was significantly associated with PC1 score (β = 18.63, p = 9.94^e-11^), and the overall model explained 79% of variance (adjusted R^2^ = 0.79, p = 3.003^e-10^). In addition, both 17β (β = 7.55, p = 0.002) and DES (β = 10.58, p = 8.31^e-05^) treatments were significantly associated with PC1. Genotype explained the major structure of PC1 in males.

**Figure 4:**
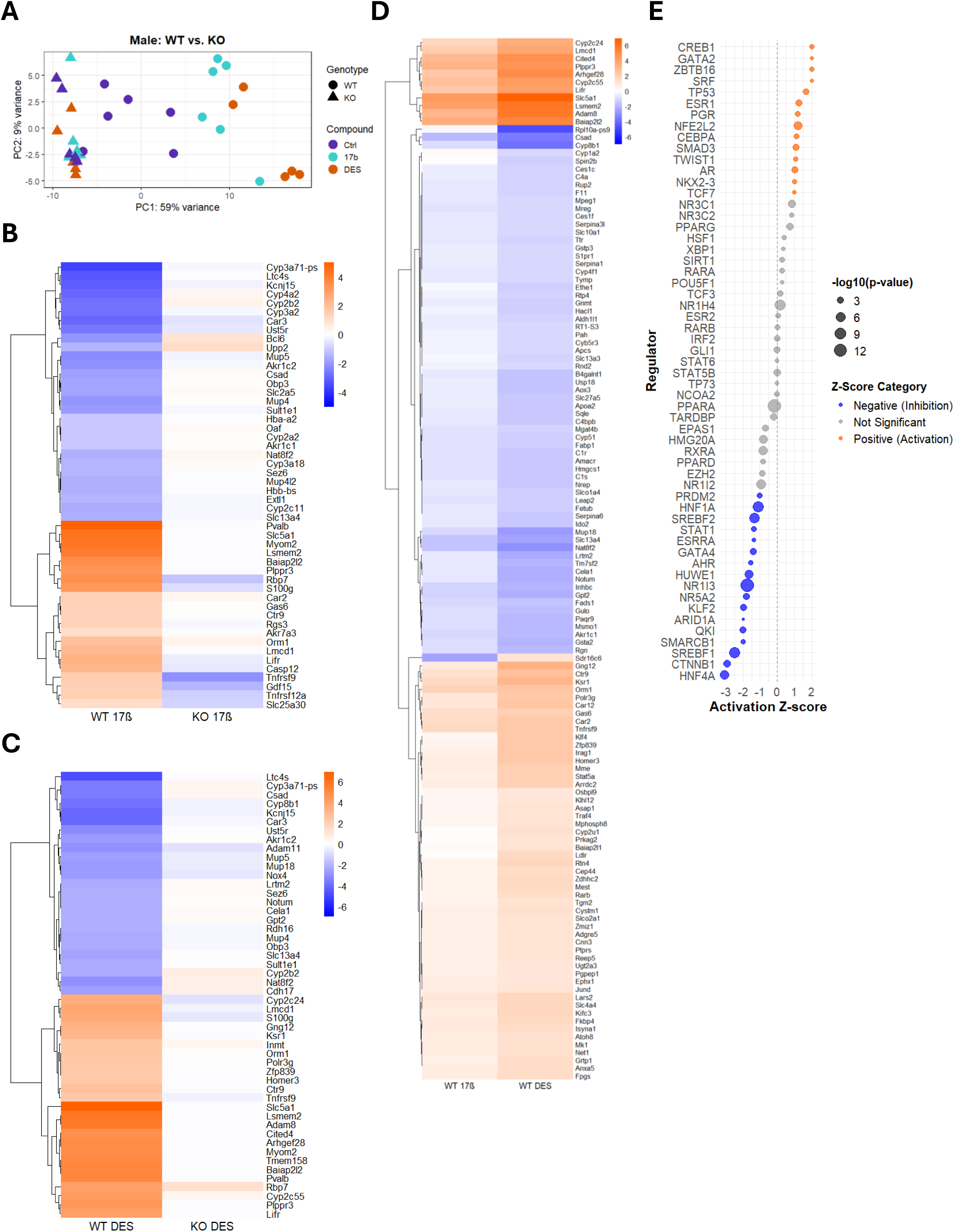
Identification of treatment-responsive DEGs and impacted upstream regulators in WT and KO male rats. (A) PCA plot of male WT and KO rats treated with control, 17β or DES. Color indicates compound, and shape indicates genotype. (B) Heatmap comparing 17β-treated male WT and KO DEGs. (C) Heatmap comparing DES-treated male WT and KO DEGs. (D) Heatmap comparing WT 17β- and DES-treated male DEGs. (E) Dot plot of impacted upstream regulators in WT males after DES treatment. Color indicates Z-Score category (gray: near zero, blue: inhibition, orange: activation) and size indicates -log10(p-value). Thresholds: p-value < 0.05, |log_2_FC| > 1.

RNA-seq identified 61 genes that were responsive to treatment in WT 17β-treated male rats and significantly different from the corresponding responses in 17β-treated KO rats (|log_2_FC| ≥ 1, p < 0.05). **Fig. 4b** depicts the top 50 up- and downregulated genes, illustrating the limited or opposite transcriptional response in KO treated rats relative to WT treated rats. In WT DES-treated males, RNA-seq identified 189 genes that were responsive to treatment and significantly different from the corresponding responses in DES-treated KO rats (|log_2_FC| ≥ 1, p < 0.05). **Fig. 4c** depicts the top 50 up and downregulated genes, illustrating the limited or opposite transcriptional response in KO treated rats relative to WT treated rats. In a direct comparison between WT 17β and DES treatments, RNA-seq identified 447 genes with treatment responses that were significantly different from each other (|log_2_FC| ≥ 1, p < 0.05). Of these, 29 genes were also significant in WT 17β-treated rats compared to the control. In WT DES-treated rats, 143 genes were also significant compared to the control. The two treatments shared 40 genes, though expression in these genes was significantly different between treatments (**Fig. 4d**). These comparisons identified genes that are treatment responsive in WT rats.

### Upstream Regulator and Pathway Analysis in WT 17β- and DES-treated males

Ingenuity Pathway Analysis (IPA) was performed on the 143 DES-responsive DEGs found in the WT rats (**Fig. 4e**). Impacted upstream regulators included HNF4α (z = -3.05), CREB1 (z = 2.0), ARID1A (z = -1.97), and STAT1 (z = -1.34), which play important roles in hepatocyte proliferation and cell growth. IPA was performed on the 29 genes responsive to 17β-treatment, though this was not enough for meaningful analysis. GSEA, however, revealed enriched pathways affected by treatment. **Table 2** shows pathways with significant enrichment (padj < 0.05) in WT 17β-treated males compared to control. Bolded pathways were significant only in 17β-treated rats after significance thresholds were applied and included positive enrichment of DNA Repair (padj = 0.003), Reactive Oxygen Species (padj = 0.022), and Oxidative Phosphorylation (padj = 0.0003) pathways. These data suggest activation of tumor-suppressive mechanisms in response to cellular stress. **Table 3** shows pathways with significant enrichment (padj < 0.05) in WT DES-treated males compared to control. Bolded pathways were significant only in DES-treated rats after significance thresholds were applied and included negative enrichment of Interferon Gamma Response (padj = 0.0004). This suggests potential dysregulation of immune surveillance. **Table 4** shows pathways that were both significant between the corresponding treatment and control WT rats as well as significantly different between treatments. Pathways included MYC Targets V1 (padj = 4.59E-08), Xenobiotic Metabolism (padj = 2.87E-12), and Bile Acid Metabolism (padj = 2.41E-05), suggesting that both treatments result in pro-proliferative responses. However, these responses are significantly different depending on the treatment.

**Table 2:** Enriched GSEA Pathways in WT 17β-treated Males. Normalized Enrichment Score (NES) indicates strength and directionality of pathway enrichment. Significance threshold padj < 0.05. Bold pathways were significant only in 17β-treated males.

| **Pathway** | **NES** | **padj < 0.05** |
|---|---|---|
| MYC Targets V1 | 2.73 | 1.19E-24 |
| Xenobiotic Metabolism | -2.15 | 1.72E-08 |
| Coagulation | -2.25 | 2.76E-08 |
| E2F Targets | 2.06 | 8.79E-08 |
| Bile Acid Metabolism | -2.09 | 4.2E-06 |
| MYC Targets V2 | 2.12 | 1.14E-05 |
| Complement | -1.85 | 6.8E-05 |
| **Oxidative Phosphorylation** | **1.73** | **0.000314** |
| G2M Checkpoint | 1.73 | 0.000333 |
| **DNA Repair** | **1.66** | **0.002846** |
| Peroxisome | -1.67 | 0.00741 |
| Fatty Acid Metabolism | -1.52 | 0.01954 |
| **Reactive Oxygen Species Pathway** | **1.67** | **0.021682** |
| mTORC1 Signaling | -1.44 | 0.029851 |
| Interferon Alpha Response | -1.50 | 0.03239 |
| Cholesterol Homeostasis | -1.55 | 0.04544 |
| **Androgen Response** | **-1.39** | **0.045493** |

**Table 3:** Enriched GSEA Pathways in WT DES-treated Males. Normalized Enrichment Score (NES) indicates strength and directionality of pathway enrichment. Significance threshold padj < 0.05. Bold pathways were significant only in DES-treated males.

| **Pathway** | **NES** | **padj < 0.05** |
|---|---|---|
| MYC Targets V1 | -2.75 | 9.16E-26 |
| Xenobiotic Metabolism | -2.30 | 5.84E-13 |
| Coagulation | -2.30 | 2.32E-10 |
| Bile Acid Metabolism | -2.11 | 2.66E-07 |
| Complement | -2.00 | 1.45E-06 |
| Interferon Alpha Response | -2.00 | 4.44E-05 |
| **Interferon Gamma Response** | **-1.71** | **0.000354** |
| E2F Targets | 1.69 | 0.000603 |
| Cholesterol Homeostasis | -1.70 | 0.007403 |
| Fatty Acid Metabolism | -1.56 | 0.007403 |
| MYC Targets V2 | 1.75 | 0.007403 |
| Peroxisome | -1.65 | 0.007403 |
| G2M Checkpoint | 1.48 | 0.012125 |
| mTORC1 Signaling | -1.42 | 0.04168 |

**Table 4:**
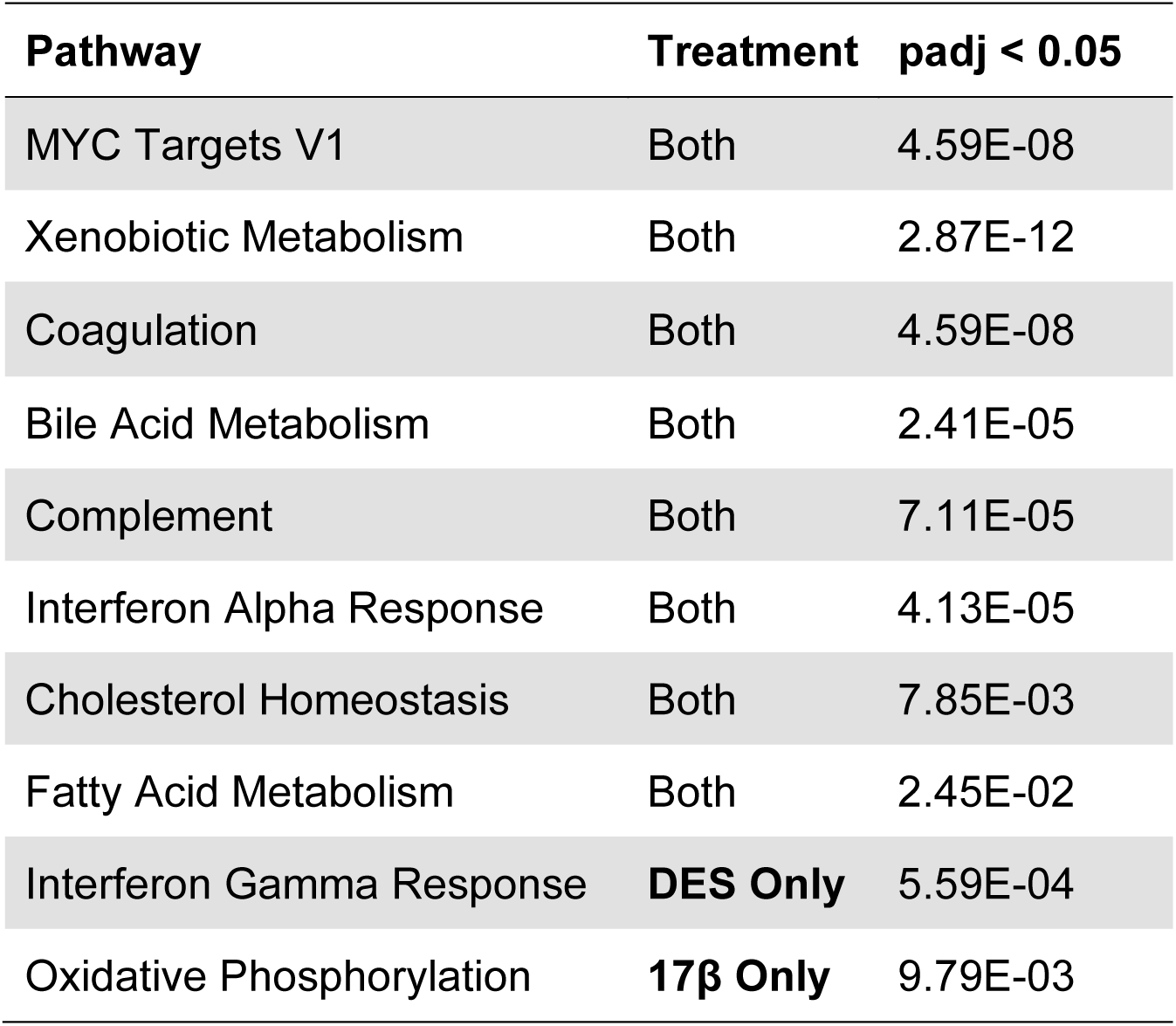
WT Male DES vs. 17β Differential Pathway Enrichment. Treatment indicates which pathways have significant enrichment in the WT control vs. treated contrast. Significance threshold padj < 0.05.

| **Pathway** | **Treatment** | **padj < 0.05** |
|---|---|---|
| MYC Targets V1 | Both | 4.59E-08 |
| Xenobiotic Metabolism | Both | 2.87E-12 |
| Coagulation | Both | 4.59E-08 |
| Bile Acid Metabolism | Both | 2.41E-05 |
| Complement | Both | 7.11E-05 |
| Interferon Alpha Response | Both | 4.13E-05 |
| Cholesterol Homeostasis | Both | 7.85E-03 |
| Fatty Acid Metabolism | Both | 2.45E-02 |
| Interferon Gamma Response | **DES Only** | 5.59E-04 |
| Oxidative Phosphorylation | **17β Only** | 9.79E-03 |

### Hepatomegaly is present in WT female rats treated with diethylstilbestrol

Females showed remarkably similar results to males regarding LW:BW ratio. As with males, there were no significant changes in LW:BW ratio in either WT or KO rats treated with 17β compared to control (**Fig.5a**). In addition, KO rats treated with DES did not display any significant changes. However, WT DES-treated rats showed a significant increase in LW:BW ratio compared to both control and 17β-treated rats. Like males, WT female rats treated with 17β or DES showed a significant increase in hepatocyte proliferation compared to control, as evidenced by Ki67 IHC staining (**Fig. 5b-c**). Unlike males, the increase in proliferation after 17β-treatment in WT female rats was comparable to the increase seen in DES-treated WT female rats. There was no proliferation in the livers of vehicle-treated control rats or in KO rats treated with either compound (**Fig. 5b**). Though proliferation was seen in WT rats after both treatments, LW:BW ratio only increased in DES-treated WT female rats.

**Figure 5:**
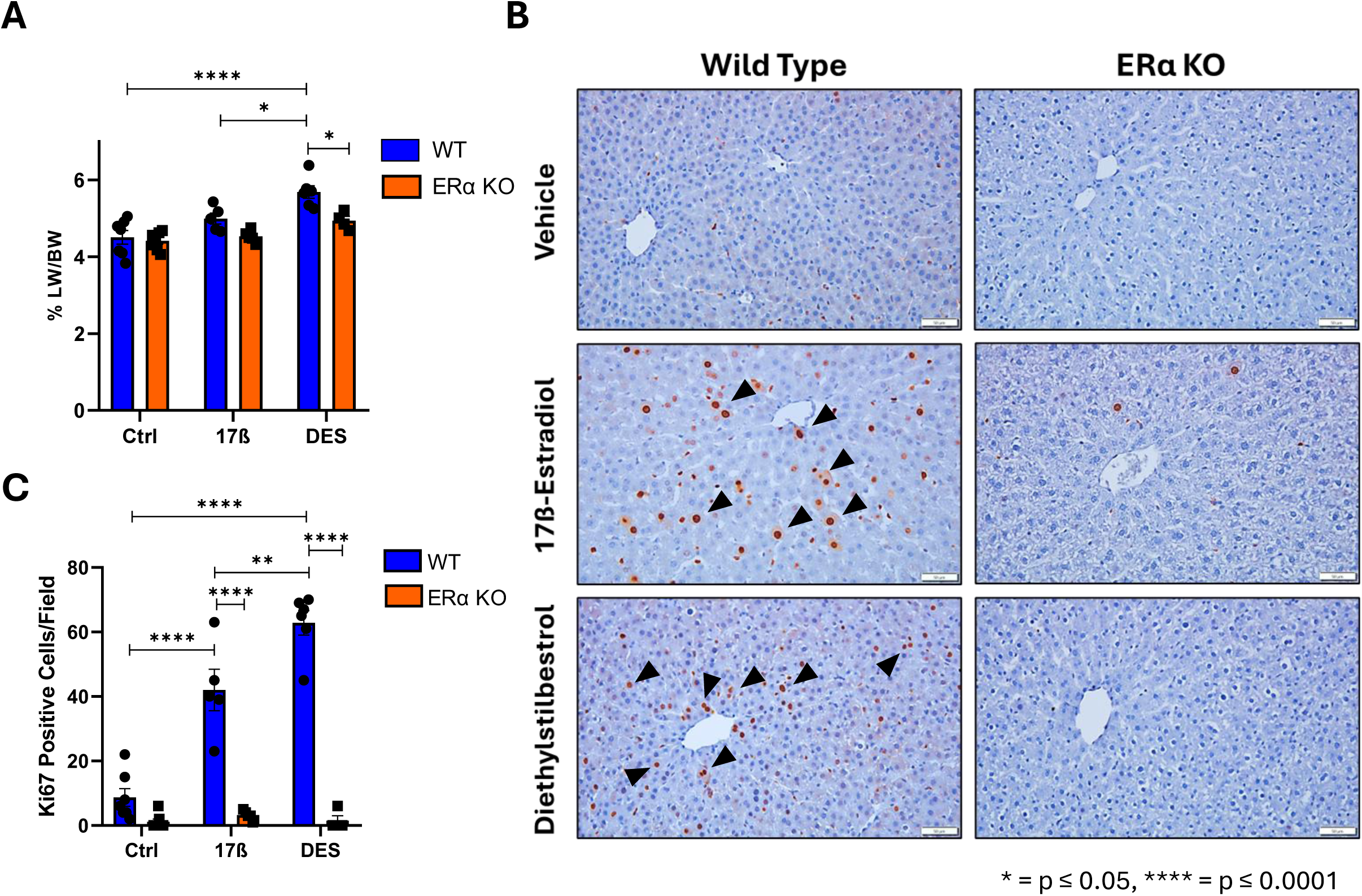
Effects of 17β and DES treatment on female WT and KO rats. (A) LW:BW ratio in female WT and KO rats treated with control, 17β-estradiol (17β), or diethylstilbestrol (DES). (B) Quantification of Ki67 in female WT and KO rats treated with control, 17β, or DES. (C) Ki67 immunohistochemistry staining (IHC) of female WT and KO rats treated with control, 17β, or DES. *=p<0.05, ****=p<0.0001. Scale: 50µm.

### Cell size increases in WT female rats treated with 17β but not with DES

A distribution plot for cell area indicated an upward shift in WT 17β-treated rats compared to other treatment groups while nucleus area was comparable across treatment groups (**Fig. 6a** and **6d**). Mean cell area was significantly increased in WT 17β-treated rats compared to WT control, WT DES-treated rats, and KO 17β-treated rats (**Fig. 6b**; **Table 5**). An interaction plot demonstrates that this increase is dependent upon genotype, as the effect is not seen in the KO treated rats (**Fig. 6c**). Furthermore, two-way ANOVA identified a significant genotype × treatment interaction (p = 0.0013). Mean nucleus area was comparable across all groups, though there was a significant increase in WT 17β-treated rats compared to WT DES-treated rats (**Fig. 6e**; **Table 5**).

**Figure 6:**
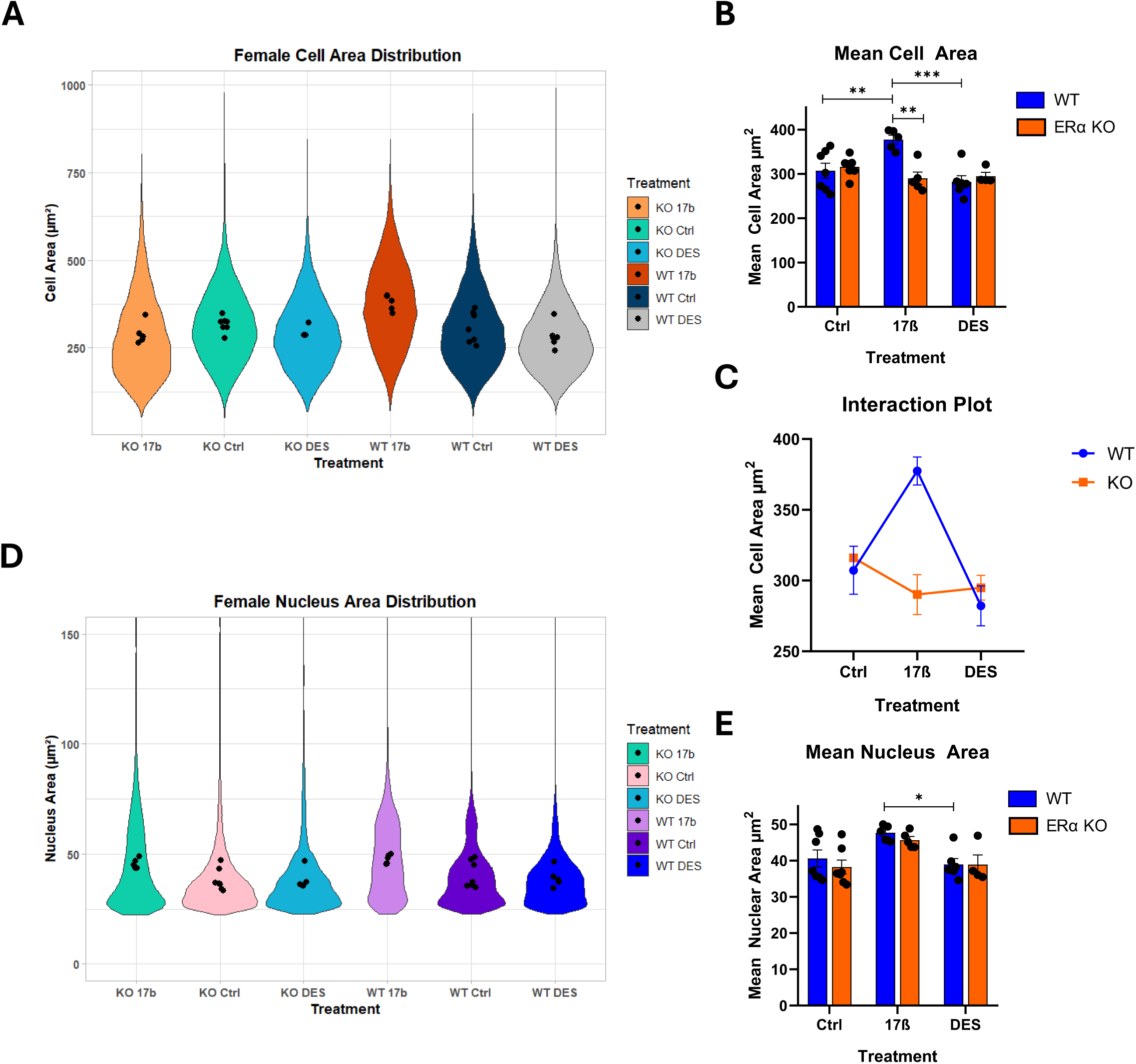
Effects of 17β and DES treatment on cell-level measurements in male WT and KO rats. (A) Distribution of cell area in female WT and KO rats treated with control, 17β, or DES. (B) Mean cell area in female WT and KO rats treated with control, 17β, or DES. (C) Interaction plot of mean cell area for female WT and KO rats treated with control, 17β, or DES. (D) Distribution of nucleus area in female WT and KO rats treated with control, 17β, or DES. (E) Mean nucleus area of female WT and KO treated with 17β, DES, or control. *=p<0.05, **=p<0.01, ***=p<0.001.

**Table 5:** Cell size measurements (µm^2^) in female Ki67 IHC staining.

|  | **WT Ctrl** | **WT 17β** | **WT DES** | **KO Ctrl** | **KO 17β** | **KO DES** |
|---|---|---|---|---|---|---|
| Mean Cell Count | 608 | 393<br>(35.4% ↓) | 619<br>(1.8% ↑) | 534 | 624<br>(16.9% ↑) | 593<br>(11.0% ↑) |
| Mean Cell Area | 307.2 | 377.5<br>(22.9% ↑) | 282.2<br>(8.2% ↓) | 316.1 | 290.2<br>(8.2% ↓) | 295.0<br>(6.7% ↓) |
| Mean Nucleus Area | 40.6 | 47.7 | 38.9 | 38.2 | 45.6 | 38.9 |

### Transcriptomic changes in female rats treated with either 17β or DES

Similar to males, PCA revealed that transcriptomic variation was strongly associated with genotype (**Fig. 7a**). In a linear model, genotype was significantly associated with PC1 score (β = -35.36, p < 2^e-16^), and the overall model explained 96% of variance (adjusted R^2^ = 0.96, p = 2.2^e-16^). In addition, DES (β = -3.53, p = 0.029) treatment was significantly associated with PC1, however 17β treatment (β = -2.09, p = 0.184) was not. As with males, genotype explained the major structure of PC1 in females.

**Figure 7:**
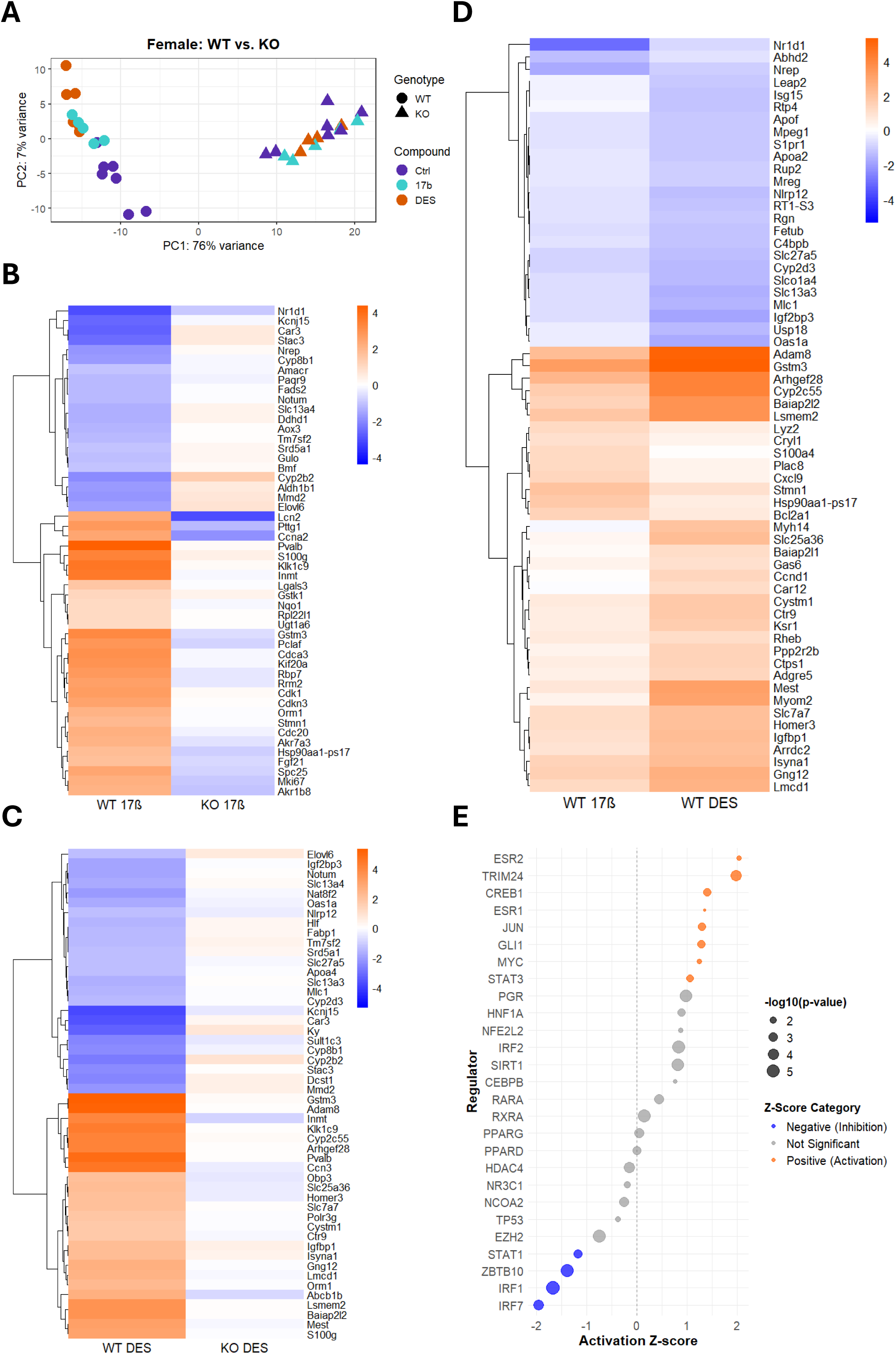
Identification of treatment-responsive DEGs and impacted upstream regulators in WT and KO female rats. (A) PCA plot of female WT and KO rats treated with control, 17β or DES. Color indicates compound, and shape indicates genotype. (B) Heatmap comparing 17β-treated female WT and KO DEGs. (C) Heatmap comparing DES-treated female WT and KO DEGs. (D) Heatmap comparing WT 17β- and DES-treated female DEGs. (E) Dot plot of impacted upstream regulators in WT females after DES treatment. Color indicates Z-Score category (gray: near zero, blue: inhibition, orange: activation) and size indicates -log10(p-value). Thresholds: p-value < 0.05, |log_2_FC| > 1.

RNA-seq identified 70 genes that were responsive to treatment in WT 17β-treated female rats and significantly different from the corresponding responses in 17β-treated KO rats (|log_2_FC| ≥ 1, p < 0.05). **Fig. 7b** depicts the top 50 up and downregulated genes, illustrating the limited or opposite transcriptional response in KO treated rats relative to WT treated rats. In WT DES-treated females, RNA-seq identified 106 genes that were responsive to treatment and significantly different from the corresponding responses in DES-treated KO rats (|log_2_FC| ≥ 1, p < 0.05). **Fig. 7c** depicts the top 50 up- and downregulated genes, illustrating the limited or opposite transcriptional response in KO treated rats relative to WT treated rats. In a direct comparison between WT 17β and DES treatments, RNA-seq identified 294 genes with treatment responses that were significantly different from each other (|log_2_FC| ≥ 1, p < 0.05). Of these, 19 were also significant in WT 17β-treated rats compared to the control. In WT DES-treated rats, 55 were also significant compared to the control. The two treatments shared 9 genes, though expression in these genes was significantly different between treatments (**Fig. 7d**). These comparisons identify genes that are treatment responsive in WT rats.

### Upstream Regulator and Pathway Analysis in WT 17β- and DES-treated females

IPA was performed on the 55 DES-responsive DEGs found in the WT rats (**Fig. 7e**). Impacted upstream regulators included MYC (z = 1.24), JUN (z = 1.30), STAT3 (z = 1.06), and CREB1 (z = 1.41), which play important rolls in proliferation and cell cycle regulation. As with males, IPA was performed on the 19 genes responsive to 17β-treatment, though this was not enough for meaningful analysis. GSEA, however, was able to identify pathways enriched in both 17β and DES treatment groups. **Table 6** shows pathways with significant enrichment (padj < 0.05) in in WT 17β-treated females compared to control. Bolded pathways were significant only in 17β-treated rats after significance thresholds were applied and included positive enrichment of Oxidative Phosphorylation (padj = 6.20E-08), Reactive Oxygen Species (0.0002), and DNA repair (0.0002) pathways. As with males, these data suggest activation of tumor-suppressive mechanisms in response to cellular stress. **Table 7** shows pathways with significant enrichment (padj < 0.05) in WT DES-treated females compared to control. Bolded pathways were significant only in DES-treated rats after significance thresholds were applied and included negative enrichment of Interferon Alpha Response (1.22E-05) and Interferon Gamma Response (padj = -0.0004). This suggests that potential dysregulation of immune surveillance is also present in females. **Table 8** shows pathways that were both significant between the corresponding treatment and control WT rats as well as significantly different between treatments. Pathways included MYC Targets V1 (padj = 8.36E-31), Xenobiotic Metabolism (padj = 3.48E-07), and E2F Targets (padj = 7.17E-03). This suggests that both treatments also result in pro-proliferative responses in females. However, these responses are significantly different depending on the treatment.

**Table 6:** Enriched GSEA Pathways in WT 17β-treated Females. Normalized Enrichment Score (NES) indicates strength and directionality of pathway enrichment. Significance threshold padj < 0.05. Bold pathways were significant only in 17β-treated females.

| **Pathway** | **NES** | **padj < 0.05** |
|---|---|---|
| MYC Targets V1 | 2.69 | 8.36E-31 |
| E2F Targets | 2.30 | 1.39E-13 |
| Coagulation | -2.30 | 5.91E-10 |
| Xenobiotic Metabolism | -2.07 | 9.63E-09 |
| **Oxidative Phosphorylation** | **1.96** | **6.20E-08** |
| Bile Acid Metabolism | -2.10 | 2.45E-07 |
| G2M Checkpoint | 1.95 | 5.71E-07 |
| Cholesterol Homeostasis | -1.92 | 3.41E-05 |
| **Reactive Oxygen Species Pathway** | **2.02** | **0.000199** |
| **DNA Repair** | **1.79** | **0.00023** |
| Complement | -1.50 | 0.00793 |
| p53 Pathway | 1.51 | 0.00909 |
| MYC Targets V2 | 1.68 | 0.00954 |
| Estrogen Response Early | -1.43 | 0.01418 |
| TNFα Signaling via NFκB | 1.46 | 0.02723 |
| Peroxisome | -1.43 | 0.03177 |
| Apoptosis | 1.45 | 0.03680 |

**Table 7:**
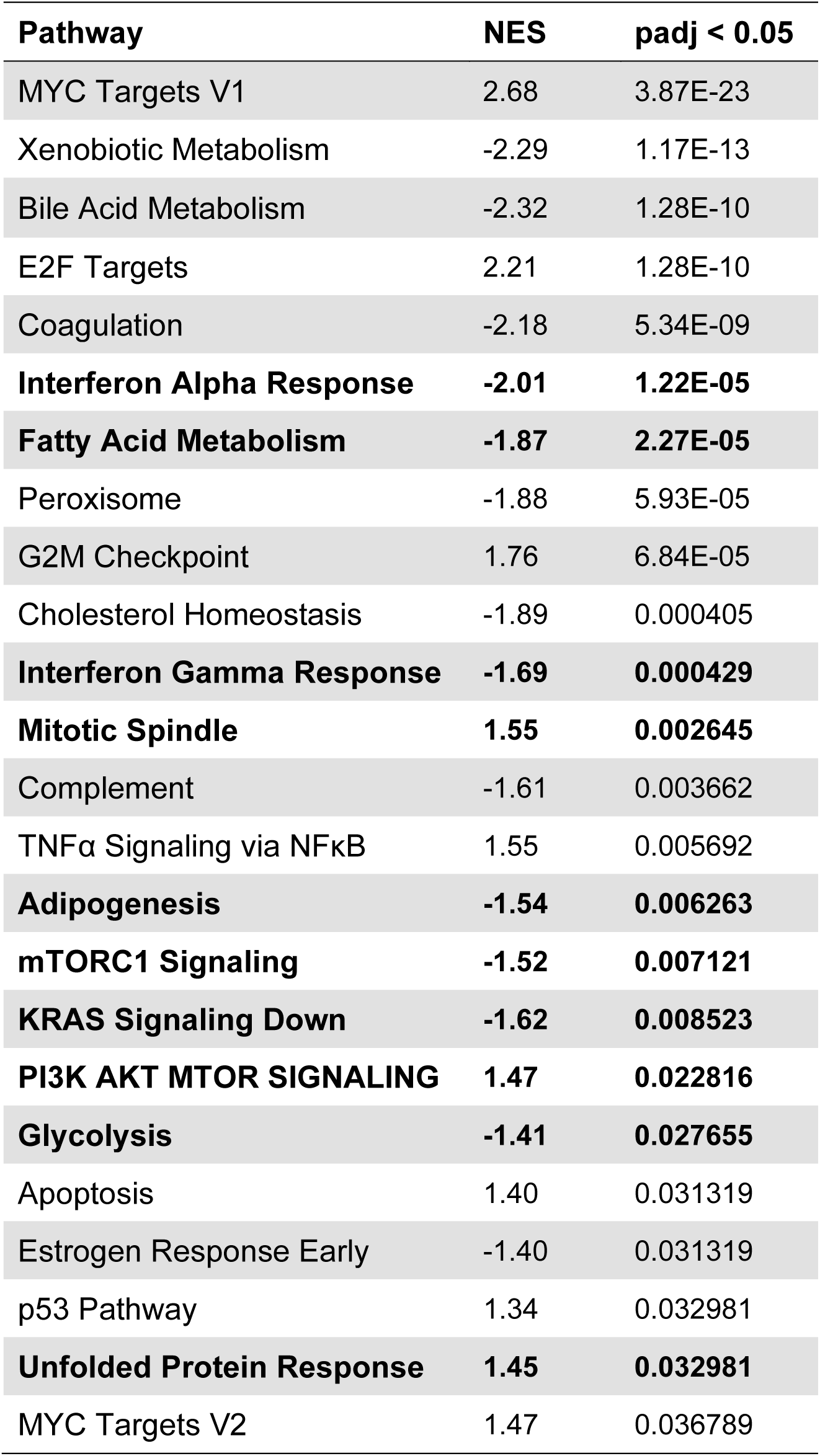
Enriched GSEA Pathways in WT DES-treated Females. Normalized Enrichment Score (NES) indicates strength and directionality of pathway enrichment. Significance threshold padj < 0.05. Bold pathways were significant only in DES-treated females.

| **Pathway** | **NES** | **padj < 0.05** |
|---|---|---|
| MYC Targets V1 | 2.68 | 3.87E-23 |
| Xenobiotic Metabolism | -2.29 | 1.17E-13 |
| Bile Acid Metabolism | -2.32 | 1.28E-10 |
| E2F Targets | 2.21 | 1.28E-10 |
| Coagulation | -2.18 | 5.34E-09 |
| **Interferon Alpha Response** | **-2.01** | **1.22E-05** |
| **Fatty Acid Metabolism** | **-1.87** | **2.27E-05** |
| Peroxisome | -1.88 | 5.93E-05 |
| G2M Checkpoint | 1.76 | 6.84E-05 |
| Cholesterol Homeostasis | -1.89 | 0.000405 |
| **Interferon Gamma Response** | **-1.69** | **0.000429** |
| **Mitotic Spindle** | **1.55** | **0.002645** |
| Complement | -1.61 | 0.003662 |
| TNFα Signaling via NFκB | 1.55 | 0.005692 |
| **Adipogenesis** | **-1.54** | **0.006263** |
| **mTORC1 Signaling** | **-1.52** | **0.007121** |
| **KRAS Signaling Down** | **-1.62** | **0.008523** |
| **PI3K AKT MTOR SIGNALING** | **1.47** | **0.022816** |
| **Glycolysis** | **-1.41** | **0.027655** |
| Apoptosis | 1.40 | 0.031319 |
| Estrogen Response Early | -1.40 | 0.031319 |
| p53 Pathway | 1.34 | 0.032981 |
| **Unfolded Protein Response** | **1.45** | **0.032981** |
| MYC Targets V2 | 1.47 | 0.036789 |

**Table 8:** WT Female DES vs. 17β Differential Pathway Enrichment. Treatment indicates which pathways have significant enrichment in the WT control vs. treated contrast. Significance threshold padj < 0.05.

| **Pathway** | **Treatment** | **padj < 0.05** |
|---|---|---|
| MYC Targets V1 | Both | 7.14E-04 |
| Xenobiotic Metabolism | Both | 3.48E-07 |
| E2F Targets | Both | 7.17E-03 |
| Coagulation | Both | 2.76E-02 |
| Peroxisome | Both | 1.27E-04 |
| Complement | Both | 1.95E-02 |
| Reactive Oxygen Species Pathway | **17β Only** | 4.90E-04 |
| DNA Repair | **17β Only** | 2.76E-02 |
| Interferon Alpha Response | **DES Only** | 9.66E-08 |
| Fatty Acid Metabolism | **DES Only** | 1.07E-11 |
| Interferon Gamma Response | **DES Only** | 2.76E-08 |
| Mitotic Spindle | **DES Only** | 6.05E-03 |
| Adipogenesis | **DES Only** | 1.19E-07 |
| mTORC1 Signaling | **DES Only** | 1.16E-04 |
| Glycolysis | **DES Only** | 1.99E-04 |

### Sexually dimorphic transcriptomic changes

Next, to determine if there is any sexual dimorphism in the transcriptomic responses to 17β and DES, we compared male and female transcriptomic data. PCA revealed that sex was a major factor driving transcriptomic variation among WT male and female rats (**Fig. 8a**). In a linear model, sex was significantly associated with PC1 score (β = 33.77, p < 2^e-16^), and the overall model explained 97% of variance (adjusted R^2^ = 0.97, p = 2.2^e-16^). Both 17β (β = -4.86, p = 0.00035) and DES (β = -4.33, p = 0.0011) treatments were also significantly associated with PC1. PC2 score was largely independent of sex but strongly associated with compound treatment (adjusted R^2^ = 0.77, p = 1.22^e-10^), with 17β (β = 9.04, p = 5.34^e-07^) and DES (β = 15.15, p = 8.26^e-12^) inducing positive shifts.

**Figure 8:**
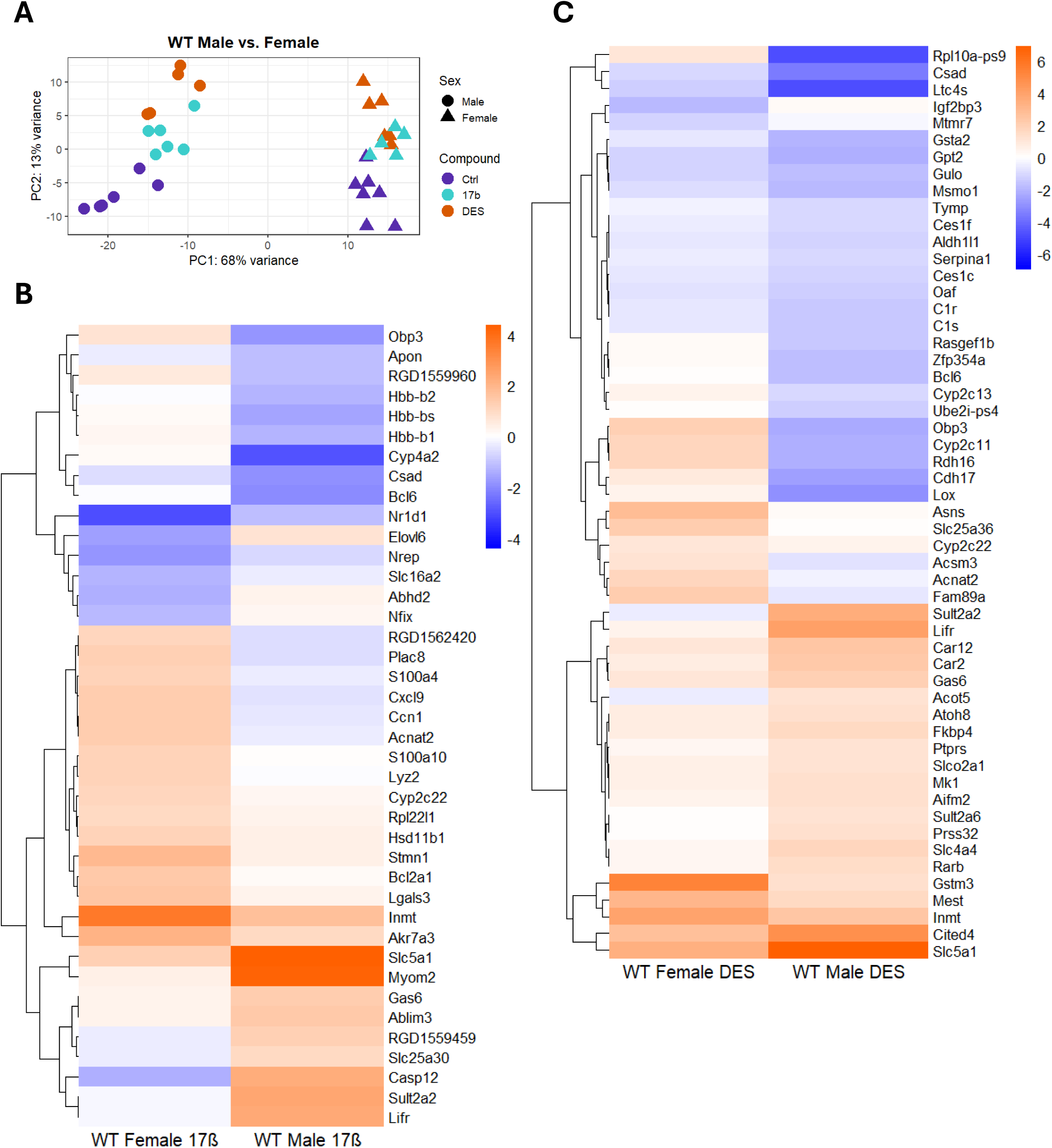
Identification of sex-responsive DEGs and impacted upstream regulators after treatment with 17β or DES. (A) PCA plot of WT male and WT female rats treated with control, 17β, or DES. Color indicates compound and shape indicates genotype. (B) Heatmap comparing 17β-treated male and female WT DEGs. (C) Heatmap comparing DES-treated male and female WT DEGs.

An RNA-seq comparison was also done for WT 17β-treated males and females as well as WT DES-treated males and females (|log_2_FC| ≥ 1, p < 0.05). The 17β comparison identified 48 DEGs that were significant in treated rats compared to control rats as well as between 17β-treated males and females. Of these, 23 were responsive in females, 25 were responsive in males, and 3 were shared between the sexes (**Fig. 8b**). The DES comparison identified 80 DEGs that were significant in treated rats compared to control rats as well as between DES-treated males and females (**Fig. 8c**). Of these, 21 were responsive in females, 59 were responsive in males, and 11 were shared between the sexes. The heatmaps of these comparisons demonstrate the differences in expression between the sexes for both treatments.

### Dose response in DES-treated WT males

We then conducted a dose response study with DES to determine if the hepatomegaly and underlying transcriptomic changes are also observed at lower doses. WT male rats (n = 5) were treated with either vehicle (control), 0.1 mg/kg, or 1 mg/kg of DES. There was a significant increase in LW:BW ratio at the 1 mg/kg dose compared to the control as well as in the 10 mg/kg dose compared to control. While there were no significant increases between doses, an increasing trend in LW:BW ratio is apparent (**Fig. 9a**). In addition, WT rats treated with DES showed an increase in proliferation based on dose, as evidenced by Ki67 IHC staining (**Fig. 9b-c**). While no significance was detected in proliferation between doses, an increasing trend is apparent.

**Figure 9:**
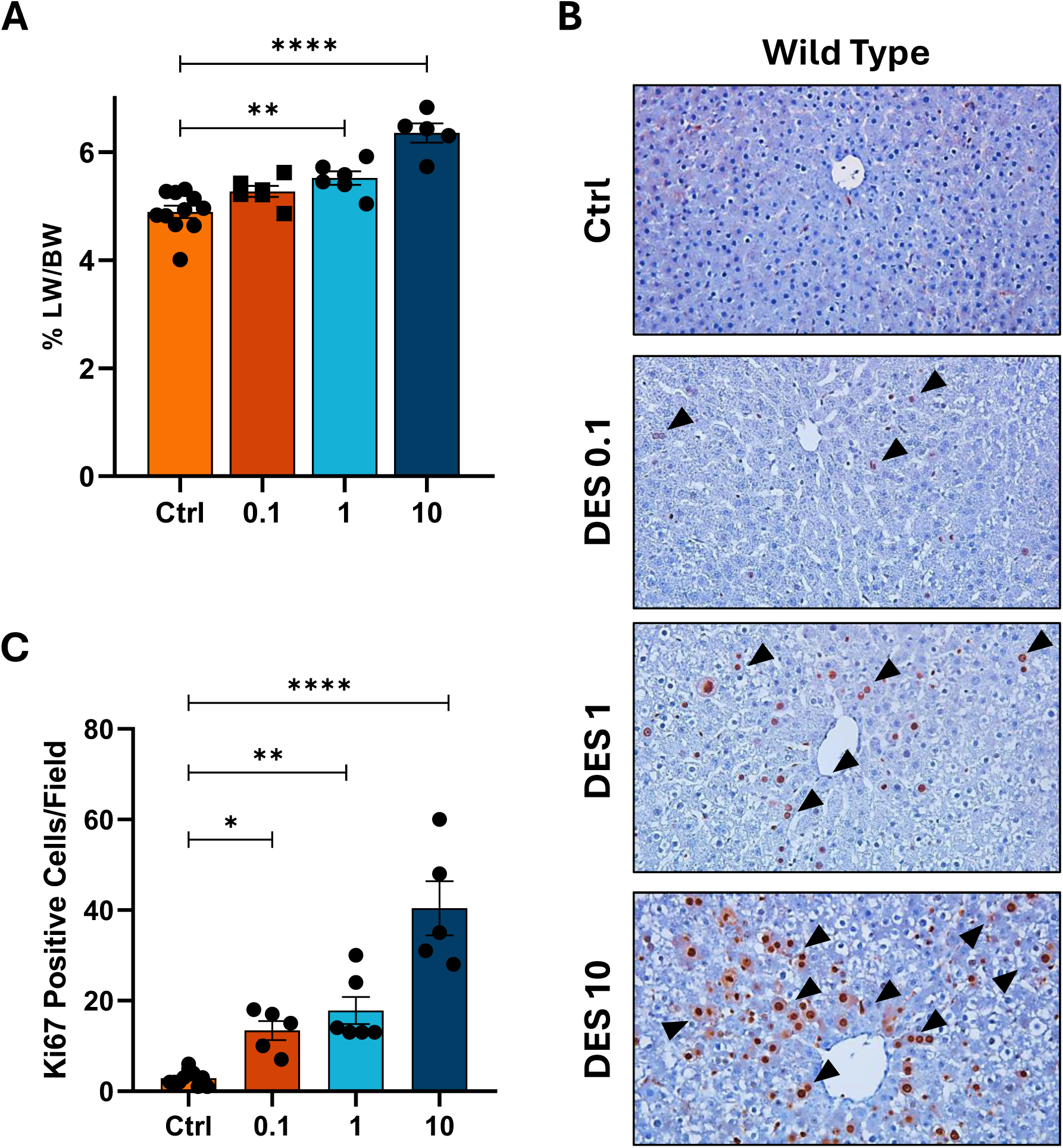
Dose effects of DES treatment on male WT rats. (A) LW:BW ratio in male WT rats treated with control, 0.1mg/kg, 1mg/kg, or 10mg/kg DES. (B) Quantification of Ki67 in male WT rats treated with control, 0.1mg/kg, 1mg/kg DES, or 10mg/kg DES. (C) Ki67 immunohistochemistry staining (IHC) of male WT rats treated with control, 0.1mg/kg, 1mg/kg, or 10mg/kg DES. *= p<0.05, **=p<0.01, ****=p<0.0001. Scale: 50µm.

Furthermore, we performed RNA-seq analysis on pooled liver samples (n = 5) from control, 0.1 mg/kg, 1 mg/kg and 10 mg/kg treated rats. We calculated log_2_FC for genes from pooled samples to identify changes in magnitude and directionality, as well as to determine if these genes followed a dose response pattern. The analysis workflow can be seen in **Fig. 1c**. DEGs determined to be significant in the 10 mg/kg WT-DES treated male replicate data were used to identify genes of interest in the pooled data. This process identified 95 genes in WT DES-treated males. A heatmap demonstrates a high degree of concordance in RNA-seq data obtained from the pooled samples and the replicate samples (**Fig. 10a**). In addition, an overall dose dependent increase in gene expression is observed in these genes of interest with the top upregulated genes consistently showing this pattern (**Fig. 10b**). However, the top downregulated genes consistently showed a non-monotonic response (**Fig. 10c**).

**Figure 10:**
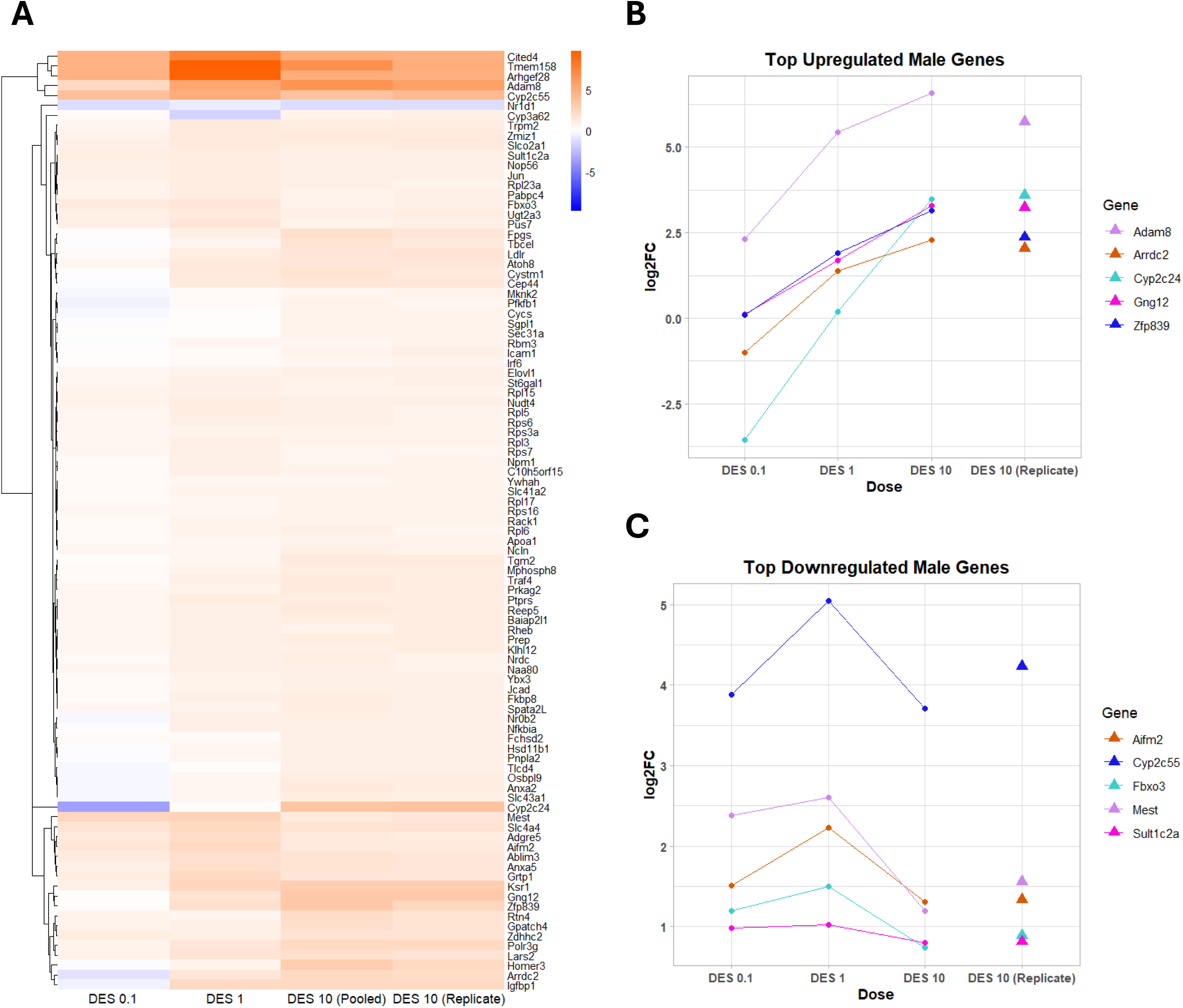
Dose response of impacted genes after DES treatment in male WT rats. (A) Dose comparison heatmap of genes in male WT rats after treatment with 0.1mg/kg, 1mg/kg, or 10mg/kg DES. Genes were chosen based on significance in male WT DES 10mg/kg replicate data. (B) Dose response of top upregulated genes in WT males after DES treatment. Additional points indicate log_2_FC for replicate data. (C) Dose response top downregulated genes in WT males after DES treatment. Additional points indicate log_2_FC for replicate data.

### Dose response in DES-treated WT females

As with males, females also showed a significant increase in LW:BW ratio at the 1 mg/kg dose compared to the control as well as in the 10 mg/kg dose compared to control. There were no significant increases between doses, but like males, an increasing trend in LW:BW ratio is apparent. Unlike males, however, LW:BW ratio appears to be similar between the 1 mg/kg and 10 mg/kg doses as opposed to increasing from 1 mg/kg to 10 mg/kg (**Fig. 11a**). As with males, WT female rats treated with DES showed an increase in proliferation based on dose, as evidenced by Ki67 IHC staining (**Fig. 11b-c**). Females also had no significant increase in proliferation between doses. However, an increasing trend is apparent.

**Figure 11:**
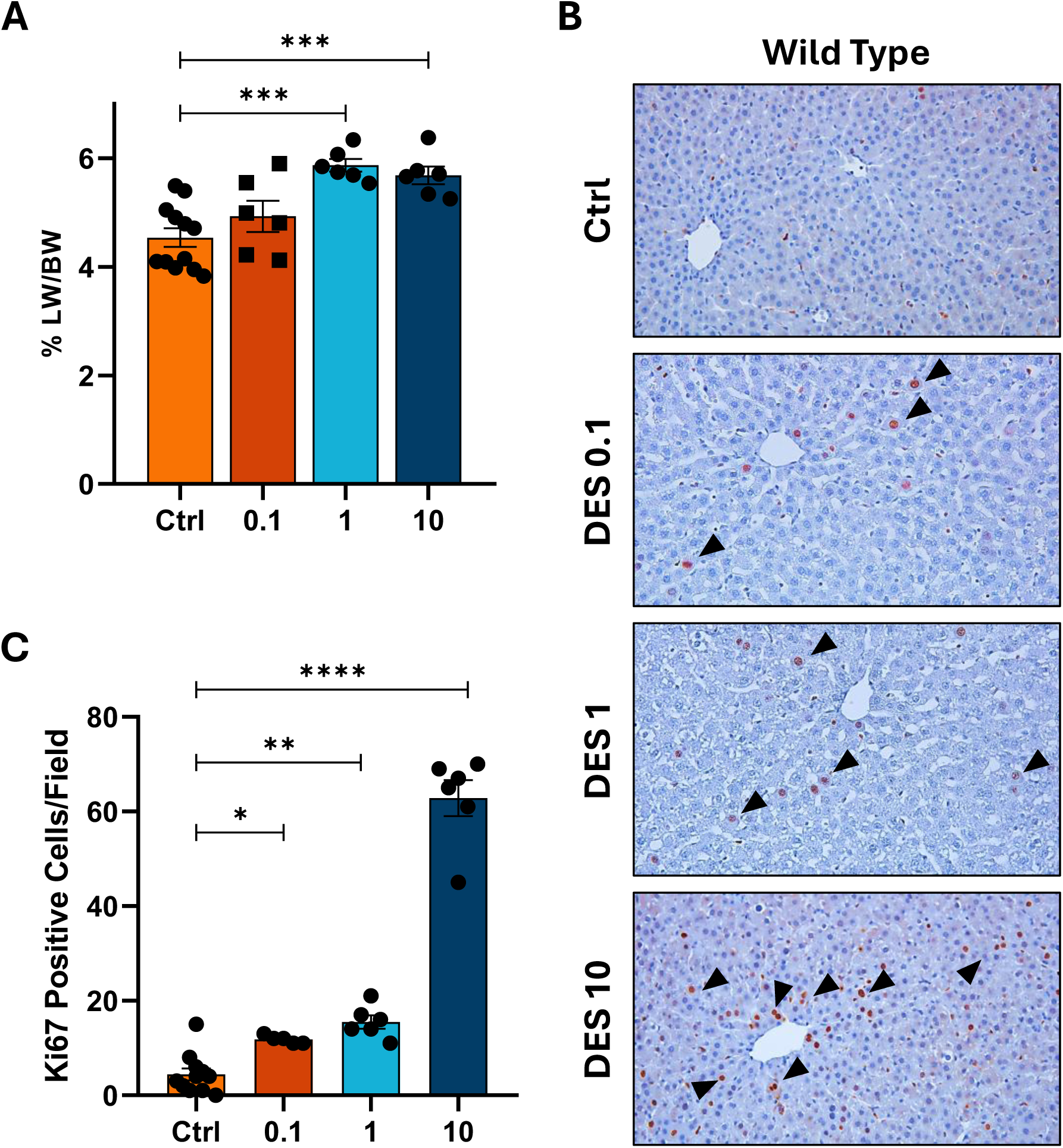
Dose effects of DES treatment on female WT rats. (A) LW:BW ratio in female WT rats treated with control, 0.1mg/kg, 1mg/kg, or 10mg/kg DES. (B) Quantification of Ki67 in female WT rats treated with control, 0.1mg/kg, 1mg/kg DES, or 10mg/kg DES. (C) Ki67 immunohistochemistry staining (IHC) of female WT rats treated with control, 0.1mg/kg, 1mg/kg, or 10mg/kg DES. *= p<0.05, **=p<0.01, ****=p<0.0001. Scale: 50µm.

To identify genes of interest in the pooled data, the same process was used for females that was used in males. This process identified 64 genes in WT DES-treated females. As with males, a heatmap demonstrates a high degree of concordance in RNA-seq analysis between pooled samples and replicate samples at the 10 mg/kg dose (**Fig. 12a**). Top upregulated genes in females also consistently showed an increase in expression with dose (**Fig. 12b**). Similar to males, top downregulated genes in females consistently showed a non-monotonic response (**Fig. 12c**). However, there were some differences between which genes appeared as the top up and downregulated in males and females.

**Figure 12:**
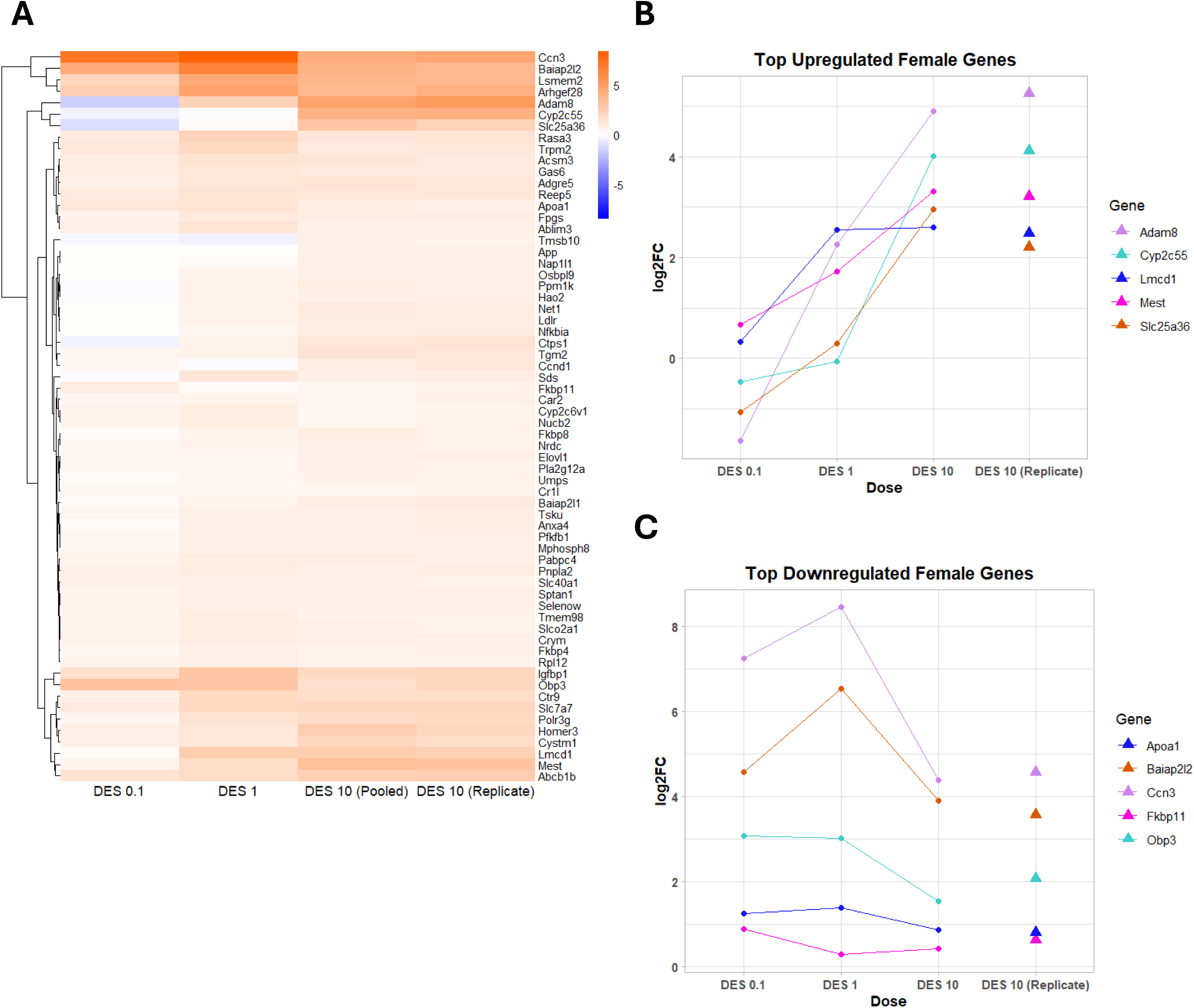
Dose response of impacted genes after DES treatment in female WT rats. (A) Dose comparison heatmap of genes in female WT rats after treatment with 0.1mg/kg, 1mg/kg, or 10mg/kg DES. Genes were chosen based on significance in male WT DES 10mg/kg replicate data. (B) Dose response of top upregulated genes in WT females after DES treatment. Additional points indicate log_2_FC for replicate data. (C) Dose response top downregulated genes in WT females after DES treatment. Additional points indicate log_2_FC for replicate data.

## Discussion

ERα is the primary mediator of endocrine signaling in the liver for both males and females, and therefore estrogen plays a significant role in proper liver function. This in turn means that EDCs will impact liver function through disruption of proper hormonal signaling. Indeed *ESR1* (the gene encoding ERα) has demonstrated causal associations with HCC and has exhibited a high number of EDC associations (Hong et al. 2026). Here, we demonstrate that exposure to exogenous 17β-estradiol (17β, the endogenous estrogenic ligand) or diethylstilbestrol (DES, a known carcinogenic EDC) activates distinct hepatic signaling patterns. Although this ligand-specific signaling divergence has been described in osteosarcoma and breast cancer cell lines (Adam et al. 2020), this phenomenon has not been examined in the liver.

To investigate the mechanisms underlying divergent estrogenic signaling in the liver, we employed a novel *Esr1*-KO rat model. Incorporating KO animals provides a critical advantage over traditional WT-only studies by allowing us to filter out ERα-independent treatment effects. In turn, this approach makes WT-specific signaling after 17β or DES exposure much clearer. This study also examines both males and females in parallel, enabling a direct assessment of the sexually dimorphic components of ERα-mediated liver signaling. The two compounds, 17β and DES, were selected for their high affinity for ERα with DES exhibiting a higher binding affinity for ERα than estradiol (Blair et al. 2000; Kuiper et al. 1997). Furthermore, comparing endogenous estrogen with DES allows us to distinguish between physiological ERα signaling and the perturbations induced by a potent EDC.

Our main finding is that treatment with either compound induces hepatocyte proliferation, a key step in HCC development. This is consistent with previous research demonstrating that estrogenic compounds can induce hepatocyte proliferation (Eagon et al. 1994; Uebi, Umeda, and Imai 2015; Batmunkh et al. 2017). However, our data also show that only DES treatment results in increased LW:BW ratio in both males and females. In WT DES-treated male rats, this effect was not caused by hepatocyte hypertrophy as evidenced by a lack of increased mean cellular area. This suggests that, while hepatocytes enter the cell cycle following both treatments, they complete the cycle and give rise to new cells only after DES treatment. Interestingly, we did see an increase in mean cellular area in 17β-treated WT females. This is consistent with previous studies that showed 17β treatment can lead to centrilobular hepatocellular hypertrophy (Biegel et al. 1998). Taken together, these data indicate that ERα activation with a known EDC (as opposed to estrogen) results in divergent signaling mechanisms. Underlying these phenotypic changes are strong transcriptomic changes in both males and females, and the minimal or absent response in KO rats indicates that these compounds are ERα specific in the liver.

In males, treatment with DES induced far more pronounced effects than 17β treatment. Notably, transcriptomic and pathway analyses indicate that DES treatment results in altered hepatic differentiation, proliferation, and growth regulation. For instance, HNF4α, the master regulator of hepatocyte differentiation was predicted to be significantly inhibited (Kotulkar, Robarts, and Apte 2023), while GSEA detected positive enrichment of MYC target gene sets. Reduced HNF4α expression is associated with increased hepatocyte proliferation and HCC progression (Gunewardena et al. 2022), and MYC is a well-known oncogene whose overexpression is reported in approximately 30–50% of HCC cases (Dai and Wang 2025; Min et al. 2021). These results are consistent with previous studies from our group which show that reduced HNF4α expression results in increased expression of c-MYC at the mRNA and protein levels (Kotulkar et al. 2024).

ARIDA1 expression is also predicted to be inhibited after DES treatment, and reduced expression has been associated with HCC development, poor prognosis, and increased c-MYC expression (Xiao et al. 2021; Xu and Tang 2021). IPA also predicted an activation of CREB1 which has been linked to HCC, particularly through induction of miR-922 (Liu et al. 2021; Shen et al. 2023). Previous research has also linked miR-922-mediated signaling to increased c-MYC and cyclin D1 expression, in part through downregulation of CYLD (Liu et al. 2017; Pannem et al. 2014). SRF, another upstream regulator predicted to be activated after DES treatment, has also been linked to HCC and upregulation of Wnt/β-catenin targets, including c-MYC and cyclin D1 (Kwon et al. 2010).

Research also shows that chronic liver damage is often accompanied by immigration of inflammatory cells that can promote formation of reactive oxygen species (ROS), which can lead to increased DNA damage and hepatocyte proliferation through cytokine production (Svinka, Mikulits, and Eferl 2014). In addition, chronic EDC exposure is known to disrupt immune homeostasis, which can drive hepatic carcinogenesis (Hong et al. 2026). In our data, transcriptomic and pathway analyses following DES treatment indicated altered hepatic immune signaling. For instance, ARIDA1 deficiency promotes MASLD and HCC through the ARID1A-FXR-bile acid-gut microbiota axis. This leads to increased bile acid accumulation (Song et al. 2026), which in turn exacerbates inflammation and causes resistance against HCC immunotherapies (Lu et al. 2025). In our data, GSEA indicates that the “Bile Acid Metabolism” pathway is negatively enriched after DES treatment, which suggests potential for bile acid accumulation.

IPA also predicted inhibition of KLF2, a transcription factor that helps regulate inflammatory responses by reducing reactive oxygen species through inhibition of NOX4 (Chen et al. 2026). GATA4 was also predicted to be inhibited, consistent with research linking its downregulation to immunosuppression, reduced CD8+ T-cell recruitment, T-cell exhaustion, and poorer HCC prognosis (Nasir et al. 2024). In conjunction, IPA predicted inhibited STAT1 expression, while GSEA showed negative enrichment of the “Interferon Gamma Response” pathway, suggesting attenuation of IFN-γ-associated JAK/STAT1 signaling. The INF-γ signaling pathway is known to induce antigen presentation, growth arrest, and apoptosis in tumor cells. However, tumor cells often hijacked this pathway to develop resistance to its antitumor effects and promote immune evasion (Dong et al. 2026; Han, Wu, and Liu 2023; Lei et al. 2025). Together, these data suggest that treatment with DES in male rats promotes a pro-oncogenic environment through enhanced cell proliferation-associated signaling and suppression of immune surveillance mechanisms.

A lack of significant DEGs in WT 17β-treated males prevented IPA identification of predicted upstream regulators. GSEA, however, identified some similar pathway enrichment to DES treatment, which included enrichment in MYC targets and bile acid metabolism. This is consistent with the increased proliferation seen in 17β-treated males. Unlike with DES-treated males, GSEA revealed positive enrichment in oxidative phosphorylation, DNA repair, and reactive oxygen species pathways. This may reflect an enhanced transcriptional response to DNA damage and cellular stress as a compensatory mechanism, which is consistent with the lack of hepatomegaly seen in 17β-treated males.

Females also showed more pronounced effects after DES treatment compared to 17β treatment in WT rats. Like males, DES-treated females also showed positive enrichment of MYC target gene sets as well as negative enrichment of bile acid metabolism. In addition, IPA also predicted activation of MYC as well as JUN. JUN is a proto-oncogene and core subunit of the Activator Protein-1 (AP-1) complex, a transcription factor linked to HCC development. Research also shows that c-MYC can be directly regulated by AP-1 (Bakiri et al. 2024). As with males, IPA also predicted activation of CREB1, consistent with a predicted activation of MYC.

WT DES-treated females also showed evidence of altered hepatic immune signaling. IPA predicted inhibition of IRF1, another transcription factor with a prominent role in INF signaling, and STAT1 expression while GSEA identified negative enrichment of INF-γ signaling. This indicates similar dysregulation of INF-γ-associated JAK/STAT1 signaling to WT DES-treated males. In females, IPA also predicts activation of STAT3, which has been identified as an oncogene in HCC that counteracts STAT1 tumor-suppressive activities (Svinka, Mikulits, and Eferl 2014). In addition, GSEA identified positive enrichment in the “TNFα Signaling via NFκB” pathway after DES treatment. Research shows that TNFα is a well-characterized pro-tumorigenic cytokine in hepatocarcinogenesis, and NFκB-induced inflammation is known to promote tumorigenesis (Yang, Kim, and Seki 2019). As with males, these data suggest that treatment with DES in female rats promotes a pro-oncogenic environment through enhanced cell proliferation-associated signaling and suppression of immune surveillance mechanisms.

17β-treated females also lacked enough significant DEGs for IPA identification of predicted upstream regulators. However, pathway analysis identified a profile similar to WT males treated with 17β. This included enrichment in MYC targets and bile acid metabolism. Also like males, WT 17β-treated females had positive enrichment in oxidative phosphorylation, DNA repair, and ROS pathways. Unlike males, GSEA identified positive enrichment in the “p53 Pathway” in 17β-treated females. These data may reflect an enhanced transcriptional response to DNA damage and cellular stress as a compensatory mechanism, which is consistent with the lack of hepatomegaly seen in 17β-treated females.

Transcriptomic analysis indicates that differences do exist between WT males and females after both treatments. Both sexes exhibited similar proliferative and pro-oncogenic signatures in addition to altered hepatic immune signaling and surveillance after DES treatment. However, in males, this proliferative response was characterized by a predicted inhibition in HNF4α that was not seen in females. As HNF4α is the master regulator of hepatic differentiation and plays a key role in proliferation, this is a significant finding. After 17β treatment, both sexes exhibited significant enrichment in oxidative phosphorylation, DNA repair, and ROS pathways. However, females also exhibited positive enrichment in the p53 signaling pathway, which indicates that the compensatory response to increased proliferation and immune response dysregulation may be stronger than what is seen in males. Regardless, these findings are consistent with the phenotypic patterns seen in WT rats after treatment with either 17β or DES.

We recognize, however, that 10 mg/kg is an exceptionally high dose. As stated previously, it was chosen because it is expected to induce tumorigenesis in a two-year bioassay (Williams et al. 1993). Therefore, we conducted dose-response studies to determine which phenotypic and transcriptomic changes occur at more physiologically relevant or environmentally realistic exposures. The endocrine system is known to be responsive to very low concentrations of hormone, which allows the enormous number of hormonally active molecules to coexist in circulation. Estradiol, for instance, has typical physiological levels of 10-900 pg/ml. Therefore, moderate changes in hormone concentration, even in low-dose ranges, can produce substantial changes in receptor occupancy, which can have significant biological effects (Vandenberg et al. 2012). For these reasons, we conducted a DES dose-response study in WT rats using doses 10- and 100-fold lower than our 10 mg/kg high dose.

Both males and females showed a clear dose response with increases in LW:BW ratio based on dose. Even the 0.1 mg/kg dose showed an increasing trend in both sexes, although this was not statistically significant compared to the control. Furthermore, Ki67 staining revealed an increase in proliferation compared to control that occurs in a dose dependent manner. This pattern was seen in both males and females. Transcriptional changes also appeared to show a dose response in both sexes, particularly in upregulated genes, which consistently showed increased expression with dose. Since dose response samples were pooled prior to RNA-seq analysis, we could not calculate statistical significance in differential expression. However, significant DEGs identified in the WT DES replicate high-dose study were used to determine genes of interest in the pooled data. In both up and downregulated genes, log_2_FC was comparable between the pooled and replicate 10 mg/kg dose. Few genes of interest showed a net downregulation in either sex, and most had a non-monotonic dose response, though this effect is often exhibited by EDCs (Vandenberg et al. 2012). This indicates that some transcriptional changes are more complex in relation to dose and highlights the fact that a high dose cannot always be used to predict low-dose effects.

While these data offer a preliminary view of divergent ERα-dependent signaling after 17β or DES treatment in males and females, several opportunities for future directions remain. For one, this study was limited to short-term exposures. Longer-term studies are needed to identify which signaling changes persist and drive both sex- and ligand-specific differences. RNA-seq analysis on replicate samples should also be done for the dose response study to identify statistically significant DEGs within that context. In addition, because the endocrine system is so sensitive, future studies should consider compound concentration in liver tissues and serum. Mechanistically, assays measuring ERα occupancy on the chromatin, such as ChIP-seq or CUT&RUN sequencing, would also help identify direct binding sites and regulatory regions affected by each ligand. Finally, this study did not account for hormonal cycling in females or postmenopausal states, which could be addressed through examination of the estrous cycle or use of ovariectomized females.

Despite these gaps, this study still reveals a promising mechanistic framework for understanding how 17β and DES differentially impact ERα-dependent signaling, both within each sex and between males and females. In males, treatment with 17β results in activation of anti-proliferative and anti-mitogenic pathways, resulting in an absence of hepatomegaly. DES treatment, however, results in pro-oncogenic signaling that isn’t tempered by such pathways, resulting in hepatomegaly. In females, treatment with either 17β or DES results in pro-oncogenic signaling through different mechanisms. Both also result in anti-proliferative and anti-mitogenic signaling. However, this effect is more attenuated in DES-treated females compared to 17β-treated females. Ultimately, this results in hepatomegaly in DES-treated females and not in 17β-treated females, further highlighting the differences between exposure to estrogen as opposed to a potent EDC (**Fig. 13**). This insight is particularly important for evaluating the risks of EDCs and for understanding how estrogenic signaling contributes to sex-specific differences in liver disease and HCC development.

**Figure 13:**
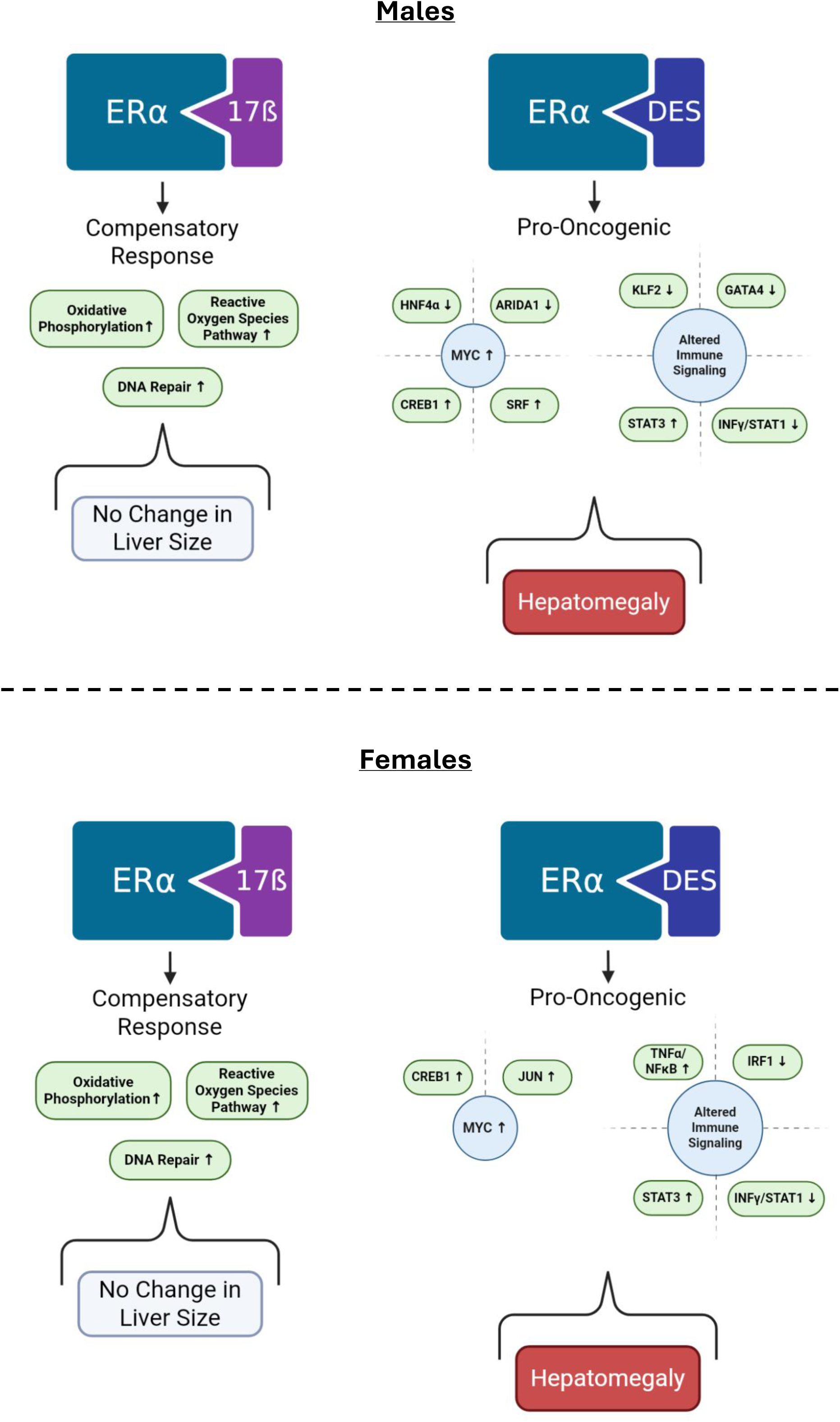
Schematic representations of potential mechanisms after ERα activation by 17β and DES in WT males and females.

## Acknowledgements

We thank Dr. Keith Tanis of Merck & Co., Inc, as well as Dr. J. Christopher Corton for their thoughtful reviews of the manuscript and for their valuable comments.

